# Roles of 12-lipoxygenase-associated lipid mediators in mood disorders and peripheral immune regulation of emotional behavior

**DOI:** 10.64898/2026.12.12.773589

**Authors:** Io Horikawa, Hirotaka Nagai, Satoshi Akiyama, Masakazu Shinohara, Guowei Chen, Wenran Qiu, Hinata Fujimoto, Yoshio Katayama, Kazuki Fujii, Keizo Takao, Mitsuhiro Iwasaki, Mukhamad Sunardi, Hideki Enomoto, Shogo Suga, Yusuke Hirabayashi, Hitoshi Uchida, Kazuki Tainaka, Yosuke Isobe, Makoto Arita, Kotaro Hattori, Hiroshi Kunugi, Shiho Kitaoka, Takashi Futamura, Tomoyuki Furuyashiki

**Affiliations:** Division of Pharmacology, Graduate School of Medicine, Kobe University, Kobe, 650-0017, Japan; Department of Clinical Pharmacology and Therapeutics, Tokushima University Graduate School of Biomedical Sciences, Tokushima, 770-8503, Japan; Department of Pharmacy, Tokushima University Hospital, Tokushima 770-8503, Japan; Department of Anatomy, Division of Histology and Cell Biology, School of Medicine, Jichi Medical University, Shimotsuke, 329-0498, Japan; Department of CNS Research, Otsuka Pharmaceutical Co., Ltd., Tokushima, 771-0192, Japan; Division of Molecular Epidemiology, Graduate School of Medicine, Kobe University, Kobe, 650-0017, Japan; The Integrated Center for Mass Spectrometry, Graduate School of Medicine, Kobe University, Kobe, 650-0017, Japan; Department of Pharmacology, Graduate School of Medical and Dental Sciences, Institute of Science Tokyo, Tokyo, 113-8510, Japan; Division of Hematology, Kobe University Hospital, Kobe 650-0017, Japan; Department of Behavioral Physiology, Faculty of Medicine, University of Toyama, Toyama, 930-0194, Japan; Life Science Research Center, University of Toyama, Toyama, 930-0194, Japan; Research Center for Idling Brain Science, University of Toyama, Toyama, 930-0194, Japan; Division of Neural Differentiation and Regeneration, Department of Physiology and Cell Biology, Kobe University Graduate School of Medicine, Kobe, 650-0017, Japan; Department of Chemistry and Biotechnology, Graduate School of Engineering, The University of Tokyo, Tokyo, 113-8656, Japan; Department of System Pathology for Neurological Disorders, Brain Research Institute, Niigata University, Niigata, 951-8585, Japan; Division of Physiological Chemistry and Metabolism, Graduate School of Pharmaceutical Sciences, Keio University, Tokyo, 105-8512, Japan; Laboratory for Metabolomics, RIKEN Center for Integrative Medical Sciences, Yokohama, 230-0045, Japan; Cellular and Molecular Epigenetics Laboratory, Graduate School of Medical Life Science, Yokohama City University, Yokohama, 230-0045, Japan; Human Biology-Microbiome-Quantum Research Center (WPI-Bio2Q), Keio University, Tokyo, 160-8582, Japan; Department of Biobanking, Medical Genome Center, National Center of Neurology and Psychiatry, Tokyo, 187-8551, Japan; Department of Mental Disorder Research, National Institute of Neuroscience, National Center of Neurology and Psychiatry, 187-8502, Tokyo, Japan; Department of Behavioral Medicine, National Institute of Mental Health, National Center of Neurology and Psychiatry, Kodaira city, Tokyo, 187-8553, Japan; Department of Psychiatry, Teikyo University School of Medicine, Tokyo 173-8605, Japan; Department of Pharmacology, School of Medicine, Hyogo Medical University, Nishinomiya, 663-8501, Japan; Well Vitality, Visionary Initiative, Institute of Science Tokyo, Kanagawa, 226-0026, Japan

## Abstract

Clinical studies implicate immune cells in mood disorders, but their roles and mechanisms remain unclear. Using comprehensive lipid mediator profiling, we found reduced plasma levels of 12-lipoxygenase (LOX)-associated lipid mediators in patients with major depressive disorder or bipolar disorder. In mice, Alox12 or Alox12/15 deletion increased anxiety-like behavior, most consistently in Alox12/15 knockout mice, whereas brain infusion of a 12-LOX-associated lipid mediator attenuated passive coping behavior. Lithium, a mood stabilizer, also attenuated anxiety-like behavior in Alox12/15 knockout mice. Expression of Alox12 and Alox12/15 was higher in bone and bone marrow than in the brain, and their deletion reduced bone marrow levels of 12-LOX-associated lipid mediators. Single-cell RNA sequencing revealed altered transcription in circulating myeloid cells and increased NKT cell proportions in Alox12/15 knockout mice, with a predicted increase in NKT-to-B cell signaling. Plasma IgM and IgG2c levels were also elevated. Importantly, B cell depletion partially attenuated anxiety-like behavior and reduced elevated c-Fos expression, a marker of neural activity, across multiple brain regions. Together, these findings link 12-LOX-associated lipid mediators to mood disorders and implicate peripheral 12-LOX-associated lipid metabolism in emotional regulation, potentially through B cell-related immune mechanisms, suggesting avenues for biomarker discovery and therapeutic development.

**One Sentence Summary:** 12-LOX-associated lipid mediators are reduced in mood disorders, while 12-LOX deficiency increases anxiety-like behavior, potentially via B cells.

## Introduction

Major depressive disorder (MDD) and bipolar disorder (BD) are leading causes of disability worldwide, yet their underlying biological mechanisms remain incompletely understood (*1, 2*). Despite advances in pharmacotherapy, many patients do not achieve sustained remission, underscoring the need for novel therapeutic targets. Although research has traditionally emphasized abnormalities in neurotransmission, synaptic plasticity, and neural circuits, growing evidence implicates immune and metabolic disturbances in the pathophysiology of mood disorders, both within and outside the brain (*3–6*).

Clinical studies have identified systemic inflammatory and immune alterations in subsets of patients with MDD and BD (*3, 4*). Experimental studies further indicate that peripheral immune cells can influence brain function and stress-related behavior. Chronic stress can promote the recruitment and activation of monocytes and neutrophils, contributing to neuroinflammatory and behavioral changes in rodents (*7, 8*). In addition, gut microbiota-dependent accumulation of IL-17-producing γδ T cells in the meninges has been implicated in stress susceptibility (*9*). Altered B cell development and experimental B cell depletion have also been reported to influence anxiety-related behavior in mice (*10, 11*). Together, these findings highlight contributions of both myeloid and lymphoid cells to emotional behavior, while leaving the mechanisms of peripheral immune-brain communication incompletely understood.

Bioactive lipid mediators are potential links between immune responses and neural function. Generated from polyunsaturated fatty acids, including arachidonic acid (AA), eicosapentaenoic acid (EPA), and docosahexaenoic acid (DHA), these molecules regulate inflammation and diverse cellular responses (*12, 13*). Early work emphasized prostaglandins and leukotrienes, whereas advances in liquid chromatography-tandem mass spectrometry (LC-MS/MS) have enabled broader profiling of lipoxygenase (LOX)-derived metabolites and specialized pro-resolving mediators, including lipoxins, resolvins, protectins, and maresins (*14, 15*). Clinical studies have reported lipid metabolic alterations in MDD and BD, with circulating lipid mediators associated with depressive symptoms or treatment responses (*16, 17*). In rodents, genetic and pharmacological studies have implicated prostaglandin and leukotriene signaling in stress-related behaviors (*18*), while administration of certain pro-resolving mediators has attenuated depression-related behaviors (*19, 20*). Lipidomic studies have also identified stress-associated changes in the brain and peripheral immune tissues (*21, 22*). Nevertheless, whether shared lipid metabolic pathways are altered in MDD and BD, and how these pathways influence emotional behavior through peripheral immune mechanisms, remain unclear.

Here, we identified reduced circulating levels of 12-LOX-associated lipid mediators, particularly 12-HETE, in patients with MDD and BD. Genetic deficiency of 12-LOX enzymes increased anxiety-like behavior in mice, with more consistent effects in Alox12/15 knockout (KO) mice, and was accompanied by alterations in bone marrow lipid mediator profiles and single cell profiles of circulating immune cell composition and transcriptional states, including enhanced NKT-to-B cell communication predicted by CellChat. Notably, B cell depletion attenuated anxiety-like behavior in Alox12/15 KO mice, while whole-brain c-Fos mapping revealed altered neural activity across multiple brain regions, with partial attenuation of genotype-associated increases following B cell depletion. Together, these findings implicate 12-LOX-associated lipid metabolism in the regulation of emotional behavior and suggest that peripheral immune mechanisms contribute to its effects.

## Results

### Reduced plasma levels of lipoxygenase-associated lipid mediators in patients with MDD and BD

To investigate alterations in circulating lipid mediator profiles across psychiatric disorders, we performed LC-MS/MS-based lipid mediator profiling of plasma samples obtained from the Biobank of the National Center of Neurology and Psychiatry (NCNP) (Fig. 1A). The first cohort included 25 healthy controls without apparent psychiatric symptoms and 25 patients each with MDD, BD, or schizophrenia, with no significant differences in age and sex among the four groups (Table S1). Quantification of lipid mediators derived from AA, EPA, and DHA revealed reduced plasma levels of several metabolites in the patient groups (Fig. 1B). Notably, three metabolites associated with the 12-lipoxygenase (12-LOX) pathway, AA-derived 12-HETE, EPA-derived 12-HEPE, and DHA-derived 14-HDHA, were significantly decreased in both MDD and BD compared with controls. In contrast, no significant reductions in these metabolites were detected in patients with schizophrenia. These findings revealed a common pattern of reduced 12-LOX-associated lipid mediators in MDD and BD.

**Figure 1.**
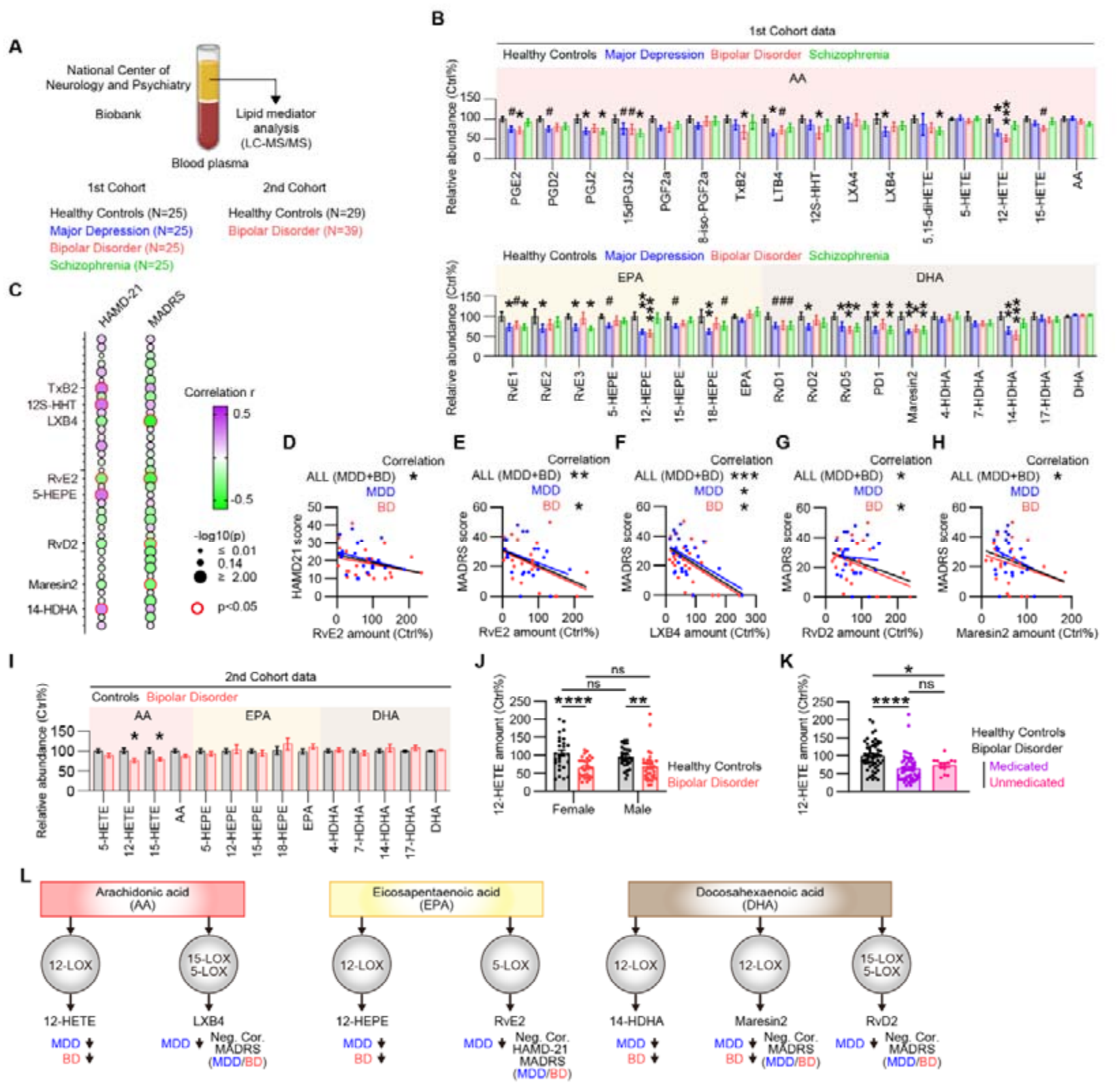
Plasma 12-LOX-associated lipid mediators are reduced in patients with MDD and BD. (A) LC-MS/MS-based analysis of plasma lipid mediators. Cohort 1 included healthy controls and patients with major depressive disorder (MDD), bipolar disorder (BD), or schizophrenia (n=25 each). Cohort 2 included controls (n=29) and BD patients (n=39). Values were normalized to cohort-specific control means. (B) Relative lipid mediator abundance in cohort 1. (C) Correlations with HAMD-21 and MADRS scores in MDD and BD, pooling cohorts for shared mediators. Dot color indicates Pearson’s r, size indicates -log10(P), and red outlines indicate P<0.05. (D-H) Correlations with HAMD-21 (D) or MADRS (E-H) in pooled MDD and BD data. (I) Relative lipid mediator abundance in cohort 2. (J, K) Plasma 12-HETE by sex (J) or psychotropic medication status (K) in controls and BD patients, pooling both cohorts. (L) Schematic of 12-LOX, 15-LOX, and 5-LOX pathways showing plasma lipid changes and depressive symptom correlations. Dots in (D-H), (J), and (K) represent participants. Data are mean ± SEM. #P<0.1, *P<0.05, **P<0.01, ***P<0.001, ****P<0.0001; ns, not significant. See also Materials and Methods and Data Files S1 and S2.

We next examined the relationships between plasma lipid mediator levels and depressive symptom severity in patients with MDD and BD, as assessed by the 21-item Hamilton Depression Rating Scale (HAMD-21) and the Montgomery-Åsberg Depression Rating Scale (MADRS). Initial correlation analyses combining patients with MDD and BD revealed significant negative correlations between several lipoxygenase-associated lipid mediators and depressive symptom scores (Fig. 1C). Among these, EPA-derived resolvin E2 (RvE2) was negatively correlated with both HAMD-21 and MADRS scores (Fig. 1D,E), whereas AA-derived lipoxin B4 (LXB4; Fig. 1F), DHA-derived resolvin D2 (RvD2; Fig. 1G), and maresin 2 (Fig. 1H) were negatively correlated with MADRS scores. We then examined these associations separately in patients with MDD and BD. In patients with BD, plasma levels of LXB4, RvD2, and RvE2 showed significant negative correlations with MADRS scores, whereas only LXB4 showed a significant negative correlation in patients with MDD. These findings suggest that lower plasma levels of several lipoxygenase-associated lipid mediators are associated with greater depressive symptom severity in patients with MDD and BD, with several of these associations also evident within the BD group.

Given the prominent alterations in lipoxygenase-associated lipid mediators observed in patients with BD, we further examined plasma metabolites associated with lipoxygenase pathways in an independent cohort consisting of 29 healthy controls and 39 patients with BD (Table S2). Consistent with the findings from the first cohort, plasma levels of 12-HETE, a 12-LOX-associated AA metabolite, were significantly lower in patients with BD than in controls (Fig. 1I). We next combined data from the first and second cohorts to examine the potential influence of sex and psychotropic medication use on plasma 12-HETE levels. The reduction in 12-HETE levels in BD was observed in both male and female participants (Fig. 1J). Furthermore, no significant difference in 12-HETE levels was detected between patients with BD receiving and not receiving psychotropic medications (Fig. 1K). Together, these findings demonstrate a reproducible reduction in circulating 12-HETE levels in BD across two independent cohorts, alongside associations between several lipoxygenase-associated lipid mediators and depressive symptom severity (Fig. 1L).

### Disruption of 12-LOX-associated lipid metabolism alters emotional behavior in mice

To investigate whether disruption of 12-LOX-mediated lipid metabolism affects emotional behavior, we examined mice deficient in enzymes responsible for 12-LOX activity (Fig. 2A). In mice, two major enzymes capable of generating 12-LOX metabolites are platelet-type 12-LOX, encoded by Alox12, and leukocyte-type 12/15-LOX, encoded by Alox15 (*23, 24*). We therefore analyzed Alox12 KO mice and Alox15 KO mice (hereafter referred to as Alox12/15 KO mice). Alox12 KO mice were generated by CRISPR/Cas9-mediated introduction of a premature stop codon into exon 4 of Alox12, whereas Alox12/15 KO mice were obtained from The Jackson Laboratory (*25*).

**Figure 2.**
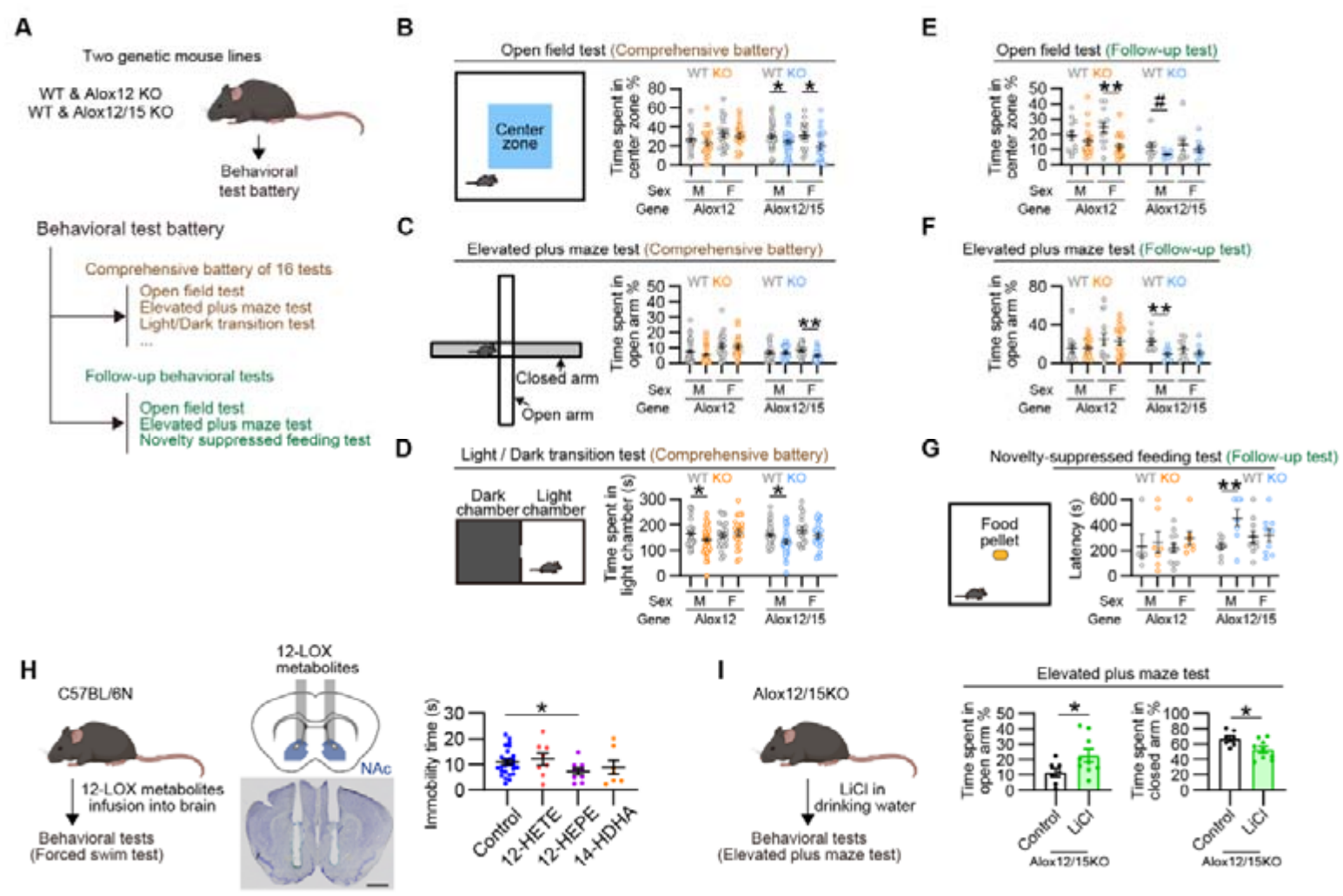
Disruption of 12-LOX-associated lipid metabolism alters emotional behavior in mice. (A) Behavioral testing in Alox12 KO and Alox12/15 KO mice and wild-type (WT) littermates. Schedules of a 16-test battery and independent follow-up tests. See Table S3 for details. (B-G) Anxiety-like behavior in the battery (B-D) and follow-up tests (E-G): time in the open-field center (%, B, E), open arms in the elevated plus maze test (%, C, F), or light chamber in the light/dark test (s, D), and the latency to feed in the novelty-suppressed feeding (s, G), shown by sex and genotype. (H) Bilateral nucleus accumbens (NAc) infusion of 12-LOX-associated lipid mediators in male C57BL/6N mice, 30 min before the forced swim test. Cannula placement is shown schematically and by Nissl staining (scale bar, 1 mm). Immobility during the first 2 min: PBS (n=26), 12-HETE (n=8), 12-HEPE (n=9), and 14-HDHA (n=7). (I) Open- and closed-arm times in the elevated plus maze test in male and female Alox12/15 KO mice given LiCl (900 mg/L drinking water; n=9) or control water (n=7). Dots in (B-I) represent individual mice. Data are mean ± SEM. #P<0.1, *P<0.05, **P<0.01. See also Materials and Methods and Data Files S1 and S2.

We first assessed behavioral phenotypes using a comprehensive battery of 16 behavioral tests (Fig. 2A, Table S3). Both male and female Alox12/15 KO mice spent less time in the center zone of the open field (Fig. 2B), and female Alox12/15 KO mice spent less time in the open arms of the elevated plus maze (Fig. 2C). In the light/dark transition test, male Alox12 KO and Alox12/15 KO mice spent less time in the light chamber (Fig. 2D). Additional behavioral alterations were observed in other tests. Male Alox12 KO mice showed reduced preference for a novel mouse in the three-chamber social interaction test, whereas female Alox12 KO mice showed reduced preference for a novel object location in the novel object location test (Table S4).

Given that anxiety-related behavioral alterations were observed across multiple tests, we further examined anxiety-like behavior in independent cohorts. In these follow-up experiments, female Alox12 KO mice spent less time in the center zone of the open field, whereas male Alox12/15 KO mice showed a similar trend (Fig. 2E). Male Alox12/15 KO mice also spent less time in the open arms of the elevated plus maze (Fig. 2F) and exhibited a longer latency to feed in the novelty-suppressed feeding test (Fig. 2G). Importantly, male Alox12/15 KO mice showed no significant change in locomotor activity, whereas female Alox12/15 KO mice exhibited increased locomotor activity. Home-cage food intake was not significantly altered in either sex (Table S4). These findings suggest that the observed anxiety-like behaviors were not simply attributable to reduced locomotor activity and that the prolonged feeding latency in the novelty-suppressed feeding test was unlikely to result from reduced baseline food intake.

Together, these results suggest that genetic deficiency of Alox12 or Alox12/15 increases anxiety-like behavior in mice, with more consistent behavioral alterations observed in Alox12/15 KO mice, although the affected behavioral measures varied across sexes and behavioral tests.

We previously reported that 12-LOX metabolites were increased in the nucleus accumbens following chronic social stress. Based on this finding, we next examined whether individual 12-LOX metabolites could modulate stress-related behavior. Among the metabolites tested, infusion of 12-HEPE, but not 12-HETE or 14-HDHA, into the nucleus accumbens significantly reduced immobility time in the forced swim test (Fig. 2H). These findings suggest that 12-HEPE can modulate behavioral responses to acute stress, further supporting a role for 12-LOX-associated lipid metabolism in emotional behavior.

Given that circulating 12-HETE levels were reproducibly reduced in patients with BD, we next examined whether the elevated anxiety-like behavior in Alox12/15 KO mice could be attenuated by lithium, a first-line mood stabilizer for BD (Fig. 2I). Lithium administration in drinking water (900 mg/L) resulted in plasma lithium concentrations (1.59 ± 0.51 mEq/L) comparable to the therapeutic range used clinically for BD (0.3-2.0 mEq/L) (*26*). In the elevated plus maze, lithium treatment reduced the time spent in the closed arms and increased the time spent in the open arms in Alox12/15 KO mice (Fig. 2I). These findings suggest that lithium treatment can partially attenuate anxiety-related behavioral alterations associated with Alox12/15 deficiency.

### 12-LOX deficiency reduces bone marrow lipid mediators and alters circulating immune cell composition and transcriptional programs

To identify potential sites of 12-LOX metabolite production, we examined the tissue distribution of Alox12 and Alox15 expression by RT-qPCR (Fig. 3A). Although genetic deletion of these enzymes altered anxiety-like behavior, expression of both genes was very low in the brain but relatively high in bone and bone marrow. We therefore examined lipid mediator profiles in femoral bone marrow from Alox12 KO and Alox12/15 KO mice using LC-MS/MS (Fig. 3B, C). Given the clinical association of 12-LOX-associated lipid mediators with mood disorders and the behavioral alterations observed in both KO lines, we focused on 12-LOX-associated lipid metabolism. This analysis revealed reduced levels of 12-LOX-associated metabolites, including 12-HETE and 12-HEPE, in both KO lines compared with WT littermates, although the magnitude of these changes varied across genotypes and sexes (Fig. 3C). Changes in lipid mediators associated with other LOX pathways were not observed. Together, these findings suggest that bone marrow is an important site of 12-LOX-associated lipid metabolism, to which both Alox12 and Alox12/15 contribute.

**Figure 3.**
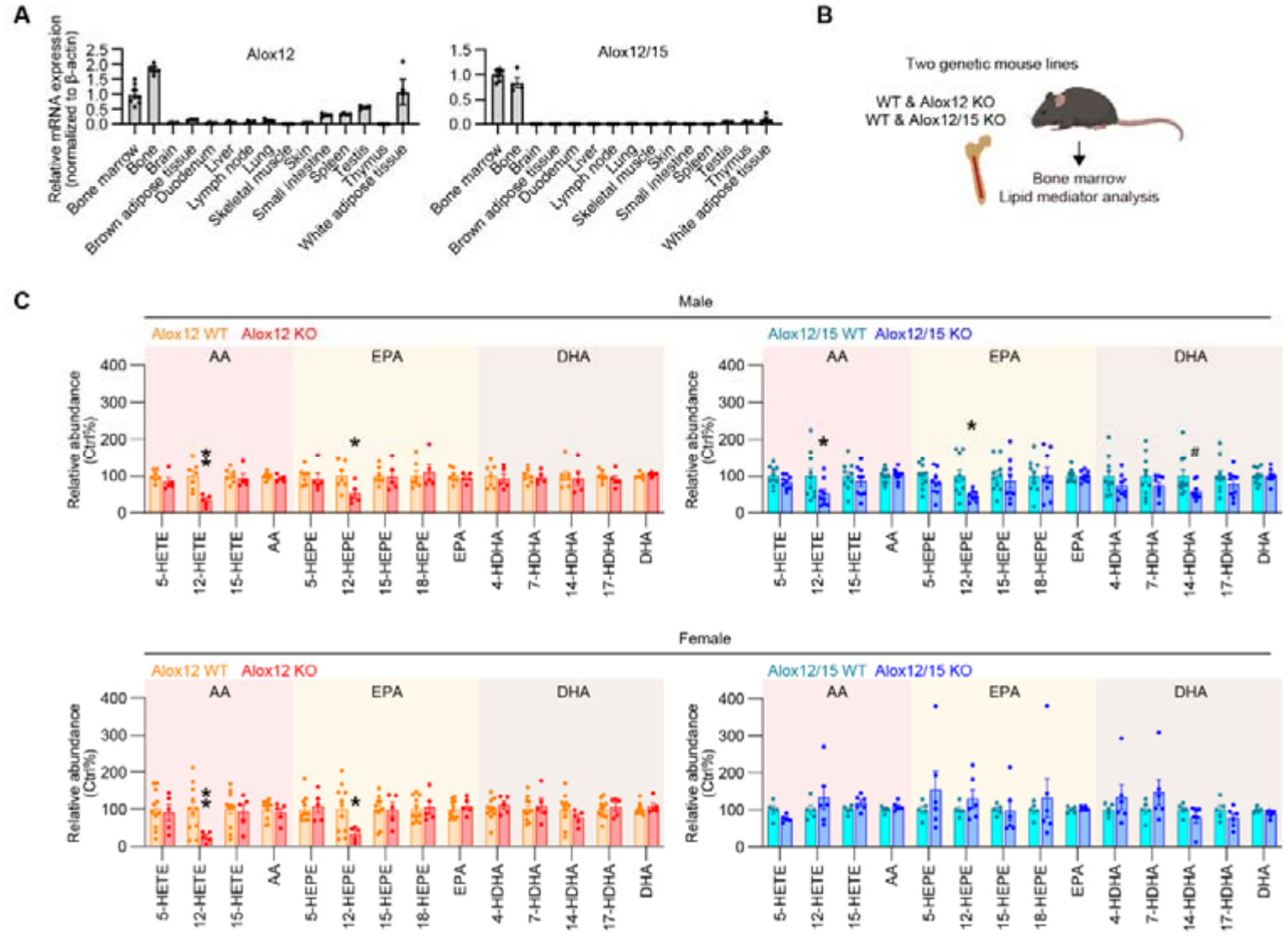
Genetic deletion of 12-LOX enzymes reduces 12-LOX-associated lipid mediators in mouse bone marrow. (A) Relative mRNA expression of Alox12 (left) and Alox12/15 (right) across tissues measured by RT-qPCR, normalized to β-actin and expressed relative to bone marrow (n = 7 for bone marrow; n = 4 for other tissues). (B) Study design for LC-MS/MS analysis of lipid mediators in femoral bone marrow from Alox12 or Alox12/15 knockout (KO) mice and their wild-type (WT) littermates. (C) Relative abundance of lipid mediators and precursor fatty acids (AA, EPA, and DHA) in bone marrow from male (top) and female (bottom) mice, normalized to the corresponding WT mean. Sample sizes (WT/KO) were 7/5 for male Alox12, 10/9 for male Alox12/15, 11/5 for female Alox12, and 5/6 for female Alox12/15 mice. Dots in (A) and (C) represent individual mice. Data are mean ± SEM. #P<0.1, *P<0.05, **P<0.01. See also Materials and Methods and Data Files S1 and S2.

Given the relatively high expression of Alox12/15 in bone marrow, we next investigated whether Alox12/15 deficiency affects circulating immune cells. We performed single-cell RNA sequencing (scRNA-seq) of whole blood from male WT and Alox12/15 KO mice (n = 3 per genotype) (Fig. 4A). After quality control, 33,901 cells from WT mice and 29,532 cells from Alox12/15 KO mice were analyzed. Based on canonical marker genes, these cells were classified into six major immune cell populations: B cells, T cells, NKT cells, NK cells, neutrophils, and monocytes (Fig. 4B, C). Further subclustering identified distinct subpopulations within each major cell population. Comparison of their relative abundances revealed significant increases in NKT cells, including both NKT1-like and NKT2-like subsets, and in ILC1 within the NK cell cluster in Alox12/15 KO mice, whereas the other major immune cell populations showed no significant changes (Fig. 4D-M and Fig. S1).

**Figure 4.**
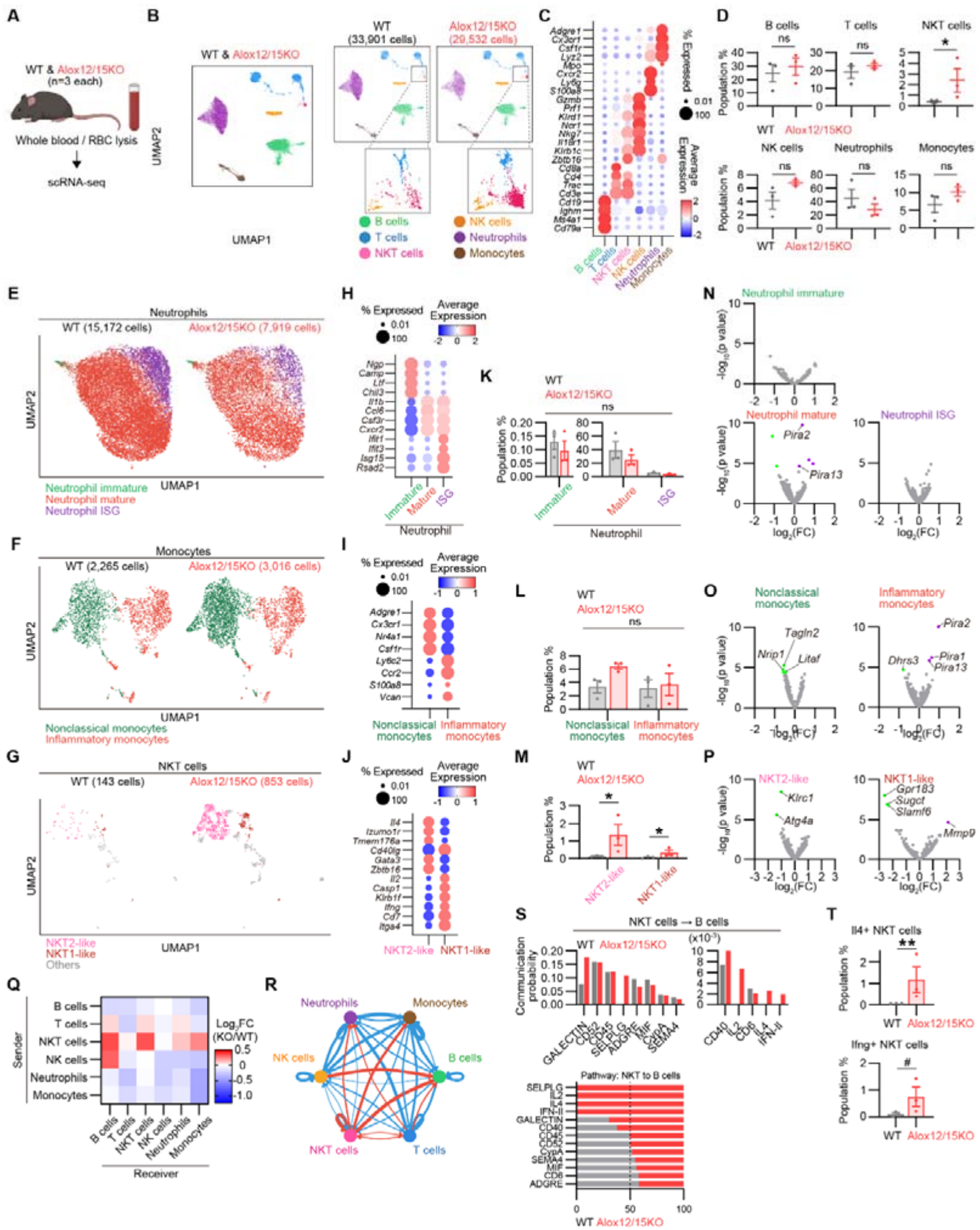
Alox12/15 KO mice show altered transcription in circulating myeloid cells and increased NKT cell proportions, with a predicted increase in NKT-to-B cell signaling. (A) Peripheral blood scRNA-seq from male wild-type (WT) and Alox12/15 knockout (KO) mice (n=3/genotype). (B, C) UMAP of 33,901 WT and 29,532 KO cells, annotated by major populations (B) using marker genes (C). (D) Frequencies of major populations among classified cells. (E-J) Re-clustered neutrophils (E), monocytes (F), and NKT cells (G), annotated by subtype markers (H-J). (K-M) Subtype frequencies. (N-P) Volcano plots comparing KO and WT gene expression in each subtype; downregulated and upregulated genes (adjusted P<0.05) are green and purple, respectively. (Q, R) Heatmap (Q) and network (R) of log2(KO/WT) fold changes in predicted CellChat communication strength. (S) Predicted pathway-level NKT-to-B cell communication probabilities and their relative strengths in WT and KO mice; dashed line indicates 50% (equal strength). (T) Proportions of Il4- or Ifng-expressing NKT cells (≥1 UMI) relative to all cells. Dots represent individual mice; data are mean ± SEM. #P<0.1, *P<0.05, **P<0.01; ns, not significant. See also Materials and Methods and Data Files S1 and S2.

To characterize transcriptional changes in these immune cell populations, we performed pseudobulk differential gene expression analysis. Among the differentially expressed genes, Pira1, Pira2, and Pira13, encoding members of the activating paired immunoglobulin-like receptor A (PIR-A) family, were upregulated in several neutrophil and monocyte subpopulations of Alox12/15 KO mice (Fig. 4N,O). These findings suggest alterations in immunoreceptor-associated transcriptional programs in circulating myeloid cells.

We further examined transcriptional changes in NKT cell subpopulations (Fig. 4P). In NKT2-like cells, Klrc1, encoding the inhibitory receptor NKG2A, and Atg4a, encoding an autophagy-related cysteine protease, were downregulated. In NKT1-like cells, Mmp9, encoding matrix metalloproteinase-9, was upregulated, whereas Gpr183, encoding an oxysterol receptor involved in immune cell trafficking, and Slamf6, encoding a receptor involved in NKT cell development and regulation, were downregulated. These findings suggest that Alox12/15 deficiency is accompanied by distinct transcriptional alterations in NKT cell subpopulations, potentially affecting their immune signaling and functional states.

To investigate whether these changes in immune cell composition and gene expression were accompanied by altered intercellular communication, we used CellChat to infer ligand-receptor-mediated interactions among the six major immune cell populations, without weighting communication probabilities by cell population size. This analysis predicted enhanced communication from NKT cells to B cells, as well as increased communication within the NKT cell population, in Alox12/15 KO mice (Fig. 4Q,R). Further analysis of the contributing ligand-receptor interactions identified alterations in several signaling pathways, including IL-2, IL-4, IFN-II, SELPLG, CD40, and galectin signaling (Fig. 4S). Notably, NKT-to-B cell communication through the IFN-II (IFN-γ) and IL-4 signaling pathways was predicted to be enhanced in Alox12/15 KO mice. Consistent with these findings, the proportions of Ifng-expressing and Il4-expressing NKT cells among all profiled blood cells were also increased in Alox12/15 KO mice (Fig. 4T).

Together, these findings suggest that Alox12/15 deficiency alters the composition and transcriptional states of circulating immune cells, particularly neutrophils, monocytes, and NKT cells, accompanied by changes in predicted NKT-mediated intercellular communication, including IFN-γ- and IL-4-associated signaling toward B cells.

### Alox12/15 deficiency alters region-specific c-Fos expression, with partial attenuation of elevated signals by B cell depletion

Given the enhanced NKT-to-B cell communication predicted in Alox12/15 KO mice, we analyzed B cell receptor (BCR) repertoires using scRNA-seq. We found no significant differences in BCR isotype usage, clonal expansion, or repertoire diversity between Alox12/15 KO and WT mice (Fig. S2). However, analysis of plasma immunoglobulin levels (Fig. 5A) revealed significantly elevated IgM and IgG2c levels in Alox12/15 KO mice (Fig. 5B), suggesting alterations in humoral immune responses despite the lack of detectable changes in BCR repertoires.

**Figure 5.**
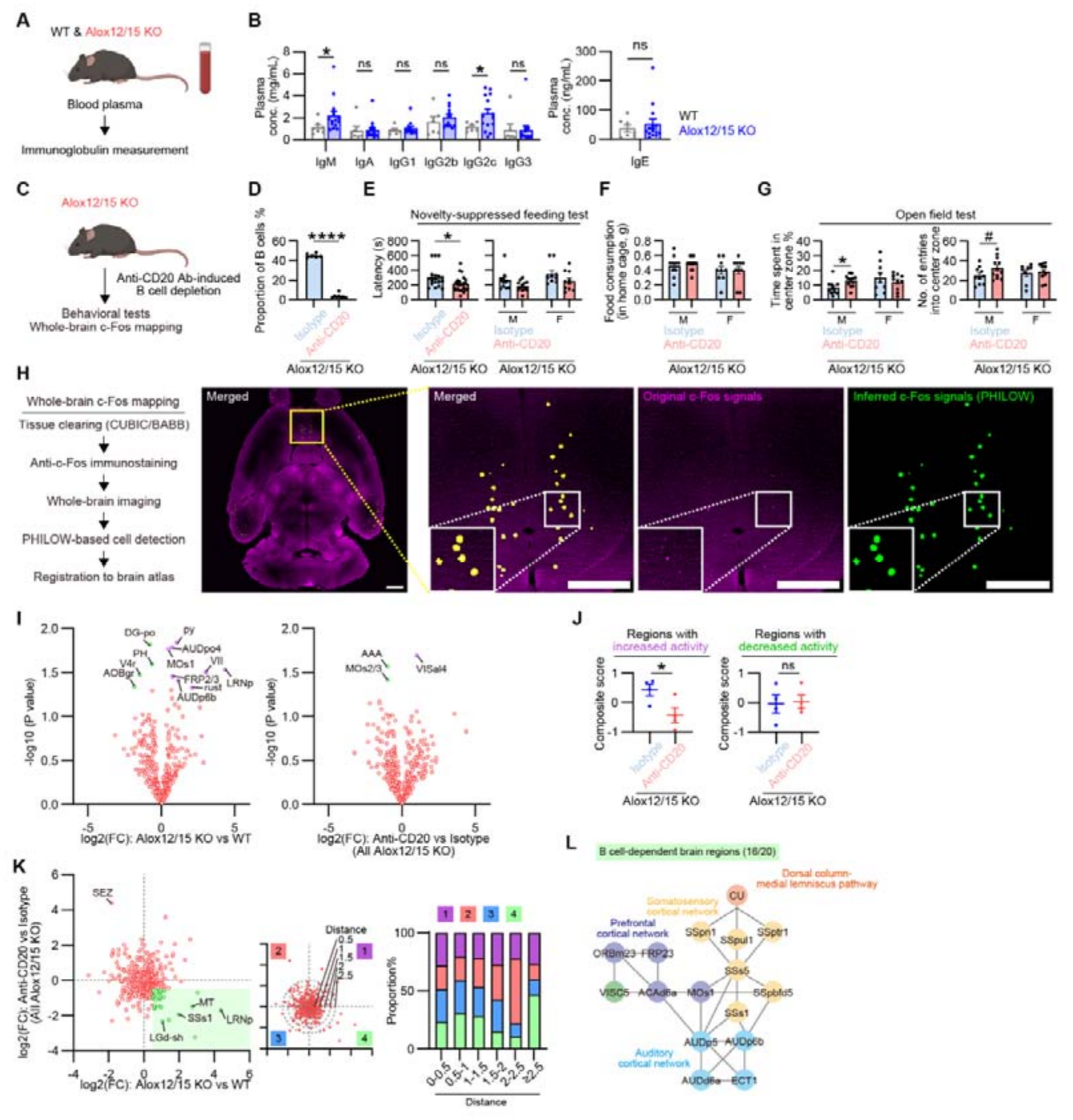
B cell depletion partially attenuates anxiety-like behavior and genotype-associated increases in c-Fos expression in Alox12/15 KO mice. (A, B) Study design (A) and plasma immunoglobulin levels (B) in wild-type (WT; n=7) and Alox12/15 KO (n=14) mice. (C, D) Study design (C) and B cell proportions (D) in isotype- (n=6) and anti-CD20-treated (n=8) KO mice. (E-G) Behavioral results in isotype- (male/female n=10/9) or anti-CD20-treated (n=12/10) KO mice. (H) Whole-brain c-Fos mapping; original and inferred signals in purple and green (scale bars, 1 mm and 500 µm). (I) Volcano plots of normalized regional c-Fos intensity comparing KO with WT (n=5 each) and anti-CD20- with isotype-treated KO mice (n=4 each). Significant increases/decreases in purple/green. (J) Composite scores of mean-normalized, log2-transformed c-Fos intensity in regions with significant WT vs. KO differences. (K) Regional c-Fos log2 fold changes (FC) for KO/WT versus anti-CD20/isotype. Green-highlighted regions show KO-upregulated and anti-CD20-downregulated c-Fos intensity (FC >0.5 and <−0.5, respectively). Sholl analysis summarizes regional distributions. (L) Reported connectivity among 16 of 20 highlighted regions. Dots in (B, D–G, J) represent individual mice. Data are mean ± SEM. #P<0.1, *P<0.05, ****P<0.0001; ns, not significant. See also Materials and Methods and Data Files S1 and S2.

We then investigated whether B cells contribute to the elevated anxiety-like behavior observed in Alox12/15 KO mice. To this end, we depleted B cells using an anti-CD20 antibody and subsequently performed behavioral tests (Fig. 5C). A single administration of the anti-CD20 antibody effectively depleted circulating B cells (Fig. 5D) without significantly altering plasma immunoglobulin levels (Fig. S3). B cell depletion shortened the latency to feed in the novelty-suppressed feeding test, with a significant effect observed when data from male and female mice were combined (Fig. 5E). This effect was not accompanied by changes in home-cage food intake (Fig. 5F), suggesting that the reduced feeding latency was unlikely to result from altered baseline food consumption. In the open field test, B cell-depleted male mice showed a significant increase in time spent in the center zone, along with a trend toward more center-zone entries (Fig. 5G). Together, these findings suggest that B cell depletion attenuates certain anxiety-related behavioral alterations in Alox12/15 KO mice.

To identify brain regions potentially involved in the behavioral effects of B cell depletion, we mapped c-Fos expression throughout the brain 90 min after the novelty-suppressed feeding test (Fig. 5C, H). Whole brains were cleared using CUBIC/BABB, immunostained for c-Fos, and imaged by light-sheet fluorescence microscopy. c-Fos signals were detected using the deep learning-based PHILOW algorithm (*27*) and registered to the Allen Mouse Brain Common Coordinate Framework. Region-by-region analysis identified significant differences in c-Fos signals between Alox12/15 KO and WT mice in several regions, including association and sensory cortices (Fig. 5I). These findings suggest that Alox12/15 deficiency is associated with region-specific alterations in neural activity.

In contrast, comparison of Alox12/15 KO mice treated with anti-CD20 or isotype control antibodies revealed significant differences in only a few brain regions, none of which overlapped with those showing significant changes between Alox12/15 KO and WT mice (Fig. 5I). To examine whether B cell depletion affected broader patterns of c-Fos expression, we calculated separate composite scores for brain regions showing significant increases or decreases in c-Fos signals in Alox12/15 KO mice relative to WT mice. For each mouse, these scores were calculated by averaging mean-normalized, log2-transformed c-Fos signal intensities across the corresponding regions (Fig. 5J). Anti-CD20 treatment significantly reduced the composite score for regions exhibiting increased c-Fos signals in Alox12/15 KO mice, whereas no significant difference was detected for regions exhibiting decreased c-Fos signals. These findings suggest that B cell depletion attenuates genotype-associated increases in c-Fos expression across multiple brain regions.

To further explore the relationship between the effects of Alox12/15 deficiency and B cell depletion across brain regions, we compared the log2 fold changes in c-Fos signals between Alox12/15 KO and WT mice with those between anti-CD20- and isotype-treated Alox12/15 KO mice. Plotting the effects of Alox12/15 deficiency against those of B cell depletion revealed that brain regions showing relatively large changes in both comparisons tended to cluster in the lower-right (fourth) quadrant (Fig. 5K). This quadrant represents regions in which c-Fos signals were increased by Alox12/15 deficiency but decreased following B cell depletion. We therefore selected 20 brain regions showing a log2 fold change greater than 0.5 following Alox12/15 deficiency and less than -0.5 following B cell depletion. Examination of their anatomical connectivity revealed that 16 of these regions belonged to interconnected brain networks involving prefrontal and sensory cortical regions (Fig. 5L). These findings suggest that B cell depletion influences distributed patterns of neural activity across interconnected brain regions in Alox12/15 KO mice.

## Discussion

In this study, we found reduced circulating levels of 12-LOX-associated lipid mediators in patients with MDD and BD. In mice, genetic deletion of 12-LOX enzymes increased anxiety-like behavior, more consistently in Alox12/15 KO mice, in which lithium partially attenuated the behavioral abnormalities. Brain infusion of a 12-LOX-associated lipid mediator also attenuated passive coping behavior. 12-LOX enzymes were expressed at relatively high levels in bone and bone marrow compared with the brain. Alox12/15 deletion reduced bone marrow 12-LOX-associated metabolites, altered circulating immune cell composition and transcriptional profiles, and increased plasma IgM and IgG2c levels. Importantly, B cell depletion attenuated anxiety-like behavior in Alox12/15 KO mice. Whole-brain c-Fos mapping further revealed alterations in neural activity across multiple brain regions, with B cell depletion partially attenuating genotype-associated increases in c-Fos expression. Together, these findings suggest a link between 12-LOX-associated lipid metabolism, peripheral immune regulation, and emotional behavior, with B cells contributing to the behavioral consequences of Alox12/15 deficiency.

### Circulating 12-LOX-associated lipid mediators in mood disorders

Although previous lipidomic studies have identified alterations in circulating lipids in patients with MDD and BD, relatively few have focused on bioactive lipid mediators (*16, 17*). In this study, we found reduced plasma levels of 12-HETE, 12-HEPE, and 14-HDHA in the first cohort of patients with MDD and BD, whereas only the reduction in 12-HETE was reproduced in an independent BD cohort. Analysis of the combined BD cohorts showed reduced 12-HETE levels in both male and female patients, with no significant difference between patients with and without ongoing psychotropic medication. These findings support a reproducible association between reduced circulating 12-HETE and BD. An earlier candidate-gene study also reported an association between a nonsynonymous polymorphism in ALOX12 and BD in a relatively small Brazilian cohort (*28*), although this association remains unconfirmed. Interestingly, the three 12-LOX-associated metabolites were not significantly correlated with depressive symptom severity, whereas several other lipid mediators, including RvE2, LXB4, RvD2, and MaR2, showed significant negative correlations. These findings raise the possibility that different lipid mediators reflect distinct aspects of mood disorders, including disease-associated alterations and current symptom severity, although longitudinal studies are needed to distinguish trait- from state-related changes. Previous studies have reported different patterns of circulating lipid mediator alterations in patients with MDD and BD. These discrepancies may reflect differences in study populations, including ethnic backgrounds, clinical conditions, and dietary intake, as well as sample collection and analytical procedures. Given that AA, EPA, and DHA are supplied through dietary intake and the remodeling of membrane phospholipids, simultaneous measurements of precursor fatty acids and related lipid species, together with dietary assessment, may help clarify these differences.

### Roles of 12-LOX-associated lipid metabolism in emotional behavior

To investigate the functional relevance of our clinical findings, we examined emotional behavior in mice deficient in Alox12 or Alox12/15, which encode enzymes with 12-LOX activity. Both KO lines exhibited increased anxiety-like behavior in several behavioral tests, although the affected behavioral measures varied across sexes and experimental series. The reasons for these variations remain unclear but may reflect context-dependent actions of multiple lipid mediators produced by these enzymes. Supporting a role for 12-LOX-associated lipid mediators in emotional behavior, infusion of 12-HEPE into the nucleus accumbens, where we previously observed increased levels of 12-LOX metabolites in stress-resilient mice (*22*), attenuated passive coping behavior. Interestingly, distinct receptors have been identified for different 12-LOX-associated lipid mediators, including GPR31 for 12-HETE and Olfr110/OR5V1 and retinoid X receptor α for 12-HEPE (*29–31*). These findings raise the possibility that individual lipid mediators act on distinct cellular targets in the brain and periphery, potentially influencing emotional behavior through different mechanisms. Notably, the positional specificity of LOX enzymes differs between humans and mice (*23*). Human ALOX12 and ALOX15 predominantly exhibit 12-LOX and 15-LOX activities toward arachidonic acid, respectively, whereas murine Alox12 predominantly exhibits 12-LOX activity and murine Alox12/15, the ortholog of human ALOX15, exhibits both activities, with a preference for 12-LOX activity. These species differences should be considered when extrapolating our findings to human mood disorders.

### Peripheral immune mechanisms linking 12-LOX-associated lipid metabolism to emotional behavior

Although Alox12 and Alox12/15 were implicated in the regulation of anxiety-like behavior, their expression was relatively high in bone and bone marrow compared with the brain, and their deletion reduced bone marrow levels of 12-LOX-associated lipid mediators. These findings raise the possibility that peripheral 12-LOX-associated lipid metabolism contributes to emotional behavior. Consistent with this possibility, single-cell RNA-seq revealed transcriptional alterations in circulating neutrophils and monocytes, an increased proportion of NKT cells, and enhanced NKT-to-B cell communication predicted by CellChat in Alox12/15 KO mice. Plasma IgM and IgG2c levels were also elevated despite limited changes in the abundance and BCR repertoire of circulating B cells. Given the established role of IFN-γ in promoting class switching to IgG2c (*32*), the increased proportion of Ifng-expressing NKT cells, together with enhanced NKT-to-B cell IFN-γ signaling predicted by CellChat, suggests that NKT cells may contribute to the elevated IgG2c levels.

Importantly, B cell depletion attenuated anxiety-like behavior and reduced the composite c-Fos score across brain regions showing genotype-associated increases in Alox12/15 KO mice. These findings suggest that B cells contribute, at least in part, to the effects of altered peripheral 12-LOX-associated lipid metabolism on neural activity and emotional behavior. In our experiments, anti-CD20 treatment effectively depleted circulating B cells within one week without significantly altering plasma immunoglobulin levels. This observation raises the possibility that B cell functions other than antibody production, such as cytokine secretion and antigen presentation, contribute to the behavioral and neural alterations. Given that B cells are present not only in circulating blood but also in bone marrow, spleen, lymph nodes, and meninges, identifying the relevant B cell populations and their functional alterations in Alox12/15 KO mice will be important. Interestingly, lithium, a mood stabilizer used to treat BD, attenuated the elevated anxiety-like behavior in Alox12/15 KO mice. Lithium has also been reported to alter immune-related markers in the peripheral blood of patients with BD (*33*). Whether immune modulation contributes to the behavioral effects of lithium in Alox12/15 KO mice remains to be determined.

However, the cellular sources and targets of the 12-LOX-associated lipid mediators involved in these processes remain unclear. Previous studies have reported Alox12/15 expression in eosinophils and certain macrophage populations and demonstrated that 12-HETE and 12-HEPE can modulate immune cell functions (*23, 34*). Identifying the cellular sources of these lipid mediators in bone marrow, determining whether they are also produced in other immune organs, and elucidating how they influence peripheral immune cells will therefore be important. Moreover, because 12-HETE and related lipid mediators can also modulate neuronal signaling, direct effects of peripherally produced lipid mediators on the brain remain a possibility (*35*).

### Limitations and future directions

This study has several limitations. The clinical analyses were cross-sectional and involved a relatively small number of patients, precluding causal inference regarding the relationship between 12-LOX-associated lipid mediators and mood disorders. In mice, we used systemic KO lines and did not identify the cell types responsible for the behavioral effects of Alox12 or Alox12/15 deficiency. We also did not directly test whether NKT cells contribute to the B cell-related behavioral changes or whether supplementation with 12-LOX-associated lipid mediators rescues the phenotype of Alox12/15 KO mice. Finally, the whole-brain c-Fos analysis was exploratory. Although altered activity in the prefrontal and sensory cortical regions has been associated with anxiety-related behaviors in rodents and with mood disorders in humans (*36*), whether the brain regions identified here contribute to anxiety-like behavior in Alox12/15 KO mice remain to be established.

Nonetheless, our findings reveal an association between 12-LOX-associated lipid mediators and mood disorders in humans and implicate 12-LOX-associated lipid metabolism in the regulation of anxiety-like behavior in mice, potentially through peripheral immune mechanisms involving B cells. These findings provide a foundation for exploring 12-LOX-associated lipid metabolism as a potential source of biomarkers and therapeutic targets for mood disorders.

## Materials and Methods

### Study Design

This study combined cross-sectional clinical lipid mediator profiling with genetic and pharmacological experiments in mice to investigate the relationship among 12-LOX-associated lipid metabolism, peripheral immune responses, neural activity, and emotional behavior. Plasma lipid mediators were analyzed by LC-MS/MS in two independent cohorts from the National Center of Neurology and Psychiatry (NCNP) Biobank. Cohort 1 comprised 100 participants (25 per group; male/female: healthy controls, 13/12; MDD, 12/13; BD, 13/12; schizophrenia, 13/12). Cohort 2, used to assess the reproducibility of findings in BD, comprised 29 controls (14/15) and 39 BD patients (21/18), including 11 patients (6/5) not receiving psychotropic medication at the time of blood sampling. Data from both cohorts were combined to examine plasma 12-HETE levels in relation to sex and psychotropic medication status. Associations between lipid mediator levels and depressive symptom severity were also examined in patients with MDD and BD. Samples from different diagnostic groups were balanced across analytical batches to minimize batch effects. Age did not differ between groups in either cohort (Supplementary Tables S1 and S2).

To investigate the functional relevance of 12-LOX-associated lipid metabolism, we examined Alox12 and Alox12/15 KO mice, using WT littermates as controls for genotype comparisons. Both KO lines underwent behavioral phenotyping and bone marrow lipidomics. Tissue expression of Alox12 and Alox12/15 was examined separately by RT-qPCR. Additional experiments focusing on Alox12/15 KO mice included peripheral blood scRNA-seq and scBCR-seq, plasma immunoglobulin measurements, antibody-mediated B cell depletion, and whole-brain c-Fos mapping. Lithium treatment was examined in Alox12/15 KO, whereas the behavioral effects of intracerebral infusion of 12-LOX-associated lipid mediators were evaluated separately in C57BL/6N mice.

Behavioral phenotyping comprised a comprehensive battery of 16 tests and follow-up tests conducted in independent cohorts. Within each batch of the comprehensive battery, the test sequence was fixed, whereas the order of removal from home cages and test chamber assignments were counterbalanced across genotypes. Behavioral data were analyzed using automated methods, including DeepLabCut for immobility scoring in the forced swim test. Sample sizes were based on previous studies using similar procedures (*22, 37, 38*). Outliers in lipid mediator measurements were identified using the ROUT method (Q = 1%), with exclusions documented in Data file S1. Sample sizes and statistical methods are detailed in the relevant Materials and Methods sections, figure legends, Table S4, and Data file S2.

### Subjects and biobanking for clinical study

Patients with MDD, BD, or schizophrenia were recruited at the National Center Hospital, NCNP, and age- and sex-matched healthy controls were recruited from the local community. Individuals with a history of central nervous system disease, severe head injury, or substance abuse were excluded. Participants were assessed by trained psychiatrists or psychologists according to DSM-IV or DSM-5 criteria (*39, 40*), based on the Mini-International Neuropsychiatric Interview (MINI) (*41, 42*), additional clinical interviews, and medical records. Healthy controls were screened for psychiatric disorders using the MINI. Clinical symptoms were assessed using the Positive and Negative Syndrome Scale (PANSS) (*43*), the GRID-Hamilton Depression Rating Scale (GRID-HAMD, 17- and 21-item) (*44*), the Montgomery-Åsberg Depression Rating Scale (MADRS) (*45*), and the Young Mania Rating Scale (YMRS) (*46*), as appropriate. Medication status at the time of blood sampling was recorded (Tables S1 and S2). All participants provided written informed consent upon enrollment in the NCNP Biobank. Biological samples and associated clinical data were collected, processed, stored, and distributed by the NCNP Biobank, a member of the National Center Biobank Network. Blood collected into EDTA-coated tubes was kept at 4 °C and centrifuged at 2,500 × g for 10 min at 4 °C. Plasma was stored at -80 °C until use. Samples and clinical data were pseudonymized before distribution, with the linkage key retained at the NCNP Biobank. The NCNP Biobank has been accredited to ISO 20387:2018 by the Japan Accreditation Board (JAB) since 2024. The study was approved by the institutional review boards of Kobe University Graduate School of Medicine and NCNP and conducted in accordance with the Declaration of Helsinki.

### Animals

Male and female C57BL/6N and C57BL/6J mice (8-16 weeks old) were purchased from Japan SLC and Jackson Laboratory Japan, respectively. Alox12 KO mice were generated on a C57BL/6N background by CRISPR/Cas9-mediated insertion of a stop-codon cassette into exon 4 of Alox12 and backcrossed to C57BL/6N for more than 2 generations. Details of the generation of the Alox12 KO line are provided in the Supplementary Materials and Methods. Alox12/15 KO mice were obtained from The Jackson Laboratory (stock no. 002778; B6.129S2-Alox15^tm1Fun/J^). The Alox12 and Alox12/15 KO lines were maintained on C57BL/6N and C57BL/6J backgrounds, respectively, by heterozygous intercrosses. WT littermates served as controls in all KO comparisons. In vitro fertilization was used for the Alox12 KO line because of poor breeding performance. Genotyping primers are listed in Table S5.

Mice were housed under controlled temperature and humidity on a 12-h light/dark cycle, with food and water available ad libitum. Mice were initially group-housed (4-5 per cage) and singly housed beginning 1 week before behavioral testing, performed at 10-16 weeks of age unless otherwise specified. Animal welfare was monitored daily, and humane endpoints were applied as needed. All procedures were designed to minimize animal suffering and use in accordance with the 3Rs (Replacement, Reduction, and Refinement), followed the National Institutes of Health Guide for the Care and Use of Laboratory Animals, and were approved by the Animal Care and Use Committees of Kobe University, the University of Toyama, and Institute of Science Tokyo.

### Lipidome Analysis

Lipidome analyses of human plasma and mouse femoral bone marrow were performed as previously described (*14, 21, 22, 47*), with minor modifications. Thawed plasma (100 μL) was mixed with excess ice-cold methanol immediately before extraction. First-cohort samples were processed in batches of 20 (five per diagnostic group), whereas second-cohort batches contained similar proportions of healthy controls and BD patients. Under deep isoflurane anesthesia, bone marrow was flushed from one femur per mouse with methanol at -20 °C after sectioning its proximal end and stored at -80 °C. Mouse comparison groups were balanced across analytical batches to minimize batch effects.

Samples were spiked with deuterated internal standards (d4-LTB4, d8-5-HETE, d4-PGE2, and d5-RvD2), and lipid mediators were extracted by solid-phase extraction using ISOLUTE C18 (EC) columns on an automated workstation (Rapid Trace+ SPE Workstation, Biotage). Lipid mediators were measured in negative-ion mode using LC-MS/MS (Nexera X2, Shimadzu; QTRAP 6500, SCIEX). Only lipid mediators quantified in at least 95% of samples were included in subsequent analyses. Each metabolite amount was first normalized to the sum of precursor fatty acids (AA, EPA, and DHA) and then to the mean value of healthy controls or WT littermates within the same analytical batch. Data are expressed as relative concentrations. Detailed procedures are described in Supplementary Materials and Methods.

### RT-qPCR

To analyze *Alox12* and *Alox12/15* mRNA expression, 8-week-old male C57BL/6N mice were deeply anesthetized with isoflurane. Before perfusion, whole blood was collected by cardiac puncture into EDTA-coated tubes. Femoral bone marrow was flushed from the distal end with 800 μL RPMI 1640 medium (FUJIFILM Wako; 189-02025) using a 21-gauge needle after removal of the proximal end. Bone marrow cells were pelleted at 200 × g for 5 min at 4 °C. Flushed femurs (bone) were snap-frozen in liquid nitrogen and pulverized, and soleus muscles were also snap-frozen. Mice were then transcardially perfused with saline or phosphate-buffered saline (PBS, pH 7.4), and thymus, spleen, axillary lymph node, lung, small intestine, liver, white and interscapular brown adipose tissues, skin, testis, and brain (excluding cerebellum and olfactory bulbs) were collected and snap-frozen.

Total RNA was extracted using TRIzol Reagent (Thermo Fisher Scientific), and its concentration and purity were assessed spectrophotometrically. cDNA was synthesized using PrimeScript RT Master Mix (Takara Bio; RR036A). qPCR was performed using PowerTrack SYBR Green Master Mix (Thermo Fisher Scientific; A46110) on a CFX384 Touch Real-Time PCR Detection System (Bio-Rad). Amplification specificity was confirmed by melting curve analysis. Primer sequences are listed in Table S5. Relative expression of *Alox12* and *Alox12/15* was calculated using the comparative Ct method, normalized to Actb, and expressed relative to bone marrow.

### Single-cell RNA sequencing

Under deep isoflurane anesthesia, whole blood was collected by cardiac puncture from male WT and Alox12/15 KO mice (n = 3 per genotype) into EDTA-coated tubes. After erythrocyte lysis, single-cell suspensions were used to prepare gene expression (scRNA-seq) and B cell receptor (scBCR-seq) libraries using the Chromium GEM-X Single Cell 5’ Reagent Kit v3 and Chromium Single Cell Mouse BCR Amplification Kit (10x Genomics), respectively.

Gene expression reads were aligned to the mouse reference genome (GRCm39) and quantified using Cell Ranger (v9.0.1; 10x Genomics). Ambient RNA contamination was corrected using SoupX (v1.6.2). After quality filtering, data were normalized using Seurat (v5.4.0) and subjected to principal component analysis (PCA), followed by Harmony integration (v1.2.4), Louvain clustering, and uniform manifold approximation and projection (UMAP) visualization. Doublets and nonimmune cells were excluded, and the remaining cells were classified into six major immune populations (B cells, T cells, NKT cells, NK cells, neutrophils, and monocytes) based on canonical marker genes. Each population was further re-clustered to identify subtypes. Differences in cell-type and subtype proportions between genotypes were assessed using propeller (speckle v1.10.0), treating each mouse as a biological replicate.

Differential gene expression was assessed using a pseudobulk approach in which SoupX-corrected UMI counts were aggregated for each subtype within each mouse (n = 3 per genotype) and analyzed using DESeq2 (v1.50.2). Genes potentially affected by ambient RNA contamination, clonally restricted antigen receptor expression, or strain-derived sequences near the targeted Alox15 locus were excluded as detailed in Supplementary Materials and Methods.

scBCR-seq data were processed using Cell Ranger (v9.0.1) with the mouse V(D)J reference and linked to B cells in the scRNA-seq dataset by cell barcode. BCR isotype usage, clonal expansion, and repertoire diversity were analyzed for each mouse.

Cell-cell communication was inferred separately for WT and Alox12/15 KO cells using CellChat (v2.2.0.9001) (*48*), based on the six major immune populations and the CellChatDB.mouse ligand-receptor database. Predicted communication strengths and pathway-level interactions were compared between genotypes. Detailed procedures for data processing and statistical analyses are provided in Supplementary Materials and Methods.

### Behavioral tests

A comprehensive battery of 16 behavioral tests was conducted in six batches of male and female Alox12 KO and Alox12/15 KO mice and their respective WT littermates, as previously described with modifications (*49–51*). The tests began at 10-11 weeks of age and were performed in the following fixed order (Table S3): general health and neurological screen, light/dark transition test, open field test, elevated plus maze test, hot plate test, social interaction test in a novel environment, rotarod test, three-chamber sociability and social novelty preference test, acoustic startle response and prepulse inhibition test, Porsolt forced swim test, nest building test, sucrose preference test, pattern separation test, object location test, contextual and cued fear conditioning test, and home cage social interaction monitoring. Within each batch, all genotypes underwent the same test on the same day, with the order of removal from home cages and test chamber assignments counterbalanced across genotypes. Apparatuses were cleaned with 70% ethanol or super-hypochlorous water after each test to minimize olfactory cues. Behavioral data were acquired automatically using NIH Image/ImageJ-based programs adapted for individual tests (*49, 50*) and available from the Mouse Phenotype Database (http://www.mouse-phenotype.org/software.html) (*52*).

Using separate cohorts of mice, we further assessed anxiety-related and passive coping behaviors using the open field, elevated plus maze, novelty-suppressed feeding, and forced swim tests, as previously described (*22, 37, 38, 53*). Behavior in the open field and elevated plus maze tests was analyzed using SMART tracking software (Panlab Harvard Apparatus, Holliston, MA, USA), and immobility in the forced swim test was quantified using DeepLabCut-based pose estimation (*54, 55*). Detailed procedures for all behavioral tests are provided in Supplementary Materials and Methods.

### Measurement of plasma immunoglobulin

Plasma concentrations of IgM, IgA, IgG1, IgG2b, IgG2c, and IgG3 were measured using the LEGENDplex Mouse Immunoglobulin Isotyping Panel (6-plex; BioLegend, San Diego, CA, USA), and IgE was measured separately using the LEGENDplex Mouse IgE Panel (1-plex; BioLegend), according to the manufacturer’s instructions. Plasma samples were incubated with isotype-specific capture beads, followed by biotinylated detection antibodies and streptavidin-phycoerythrin. Bead fluorescence was measured using a CytoFLEX S flow cytometer (Beckman Coulter, Brea, CA, USA), and immunoglobulin concentrations were calculated using five-parameter logistic (5PL) standard curves in LEGENDplex Data Analysis Software. Because C57BL/6 mice express IgG2c rather than IgG2a, the IgG2a assay, which also detects IgG2c according to the manufacturer, was used to quantify IgG2c.

### B cell depletion

B cell depletion was performed as previously described (*56*). On day 0, Alox12/15 KO mice received a single subcutaneous injection of anti-mouse CD20 monoclonal antibody (20 μg; clone 18B12, mouse IgG2a; Cat. No. Ab01110-2.0-VXM, Absolute Antibody) or mouse IgG2a isotype control antibody (clone C1.18.4; Cat. No. BE0085, Bio X Cell) in 100 μL sterile PBS. The open field and novelty-suppressed feeding tests were performed on days 2 and 6, respectively. Immediately after the novelty-suppressed feeding test, mice were deeply anesthetized with isoflurane, and blood was collected by cardiac puncture into EDTA-coated tubes. Circulating B220+ cells were quantified by flow cytometry to confirm B cell depletion, as described in Supplementary Materials and Methods.

To assess the effects of B cell depletion on plasma immunoglobulin levels, a separate cohort of Alox12/15-KO mice received the anti-CD20 antibody as described above. Blood was collected under deep isoflurane anesthesia by cardiac puncture into EDTA-coated tubes before or at 1, 3, or 5 days after antibody administration (n = 4 per time point for days 0 and 1; n = 5 per time point for days 3 and 5). Plasma was separated by centrifugation at 1,500 × g for 15 min at 4 °C and stored at -80 °C until analysis. Plasma immunoglobulin levels were measured using the LEGENDplex Mouse Immunoglobulin Isotyping Panel as described above.

### Whole brain c-Fos mapping

Four groups of mice underwent the novelty-suppressed feeding test: WT (n = 5), Alox12/15 KO (n = 5), and Alox12/15 KO mice treated with anti-CD20 (n = 4) or isotype control antibodies (n = 4). Ninety minutes after testing, mice were anesthetized with isoflurane and transcardially perfused with heparinized saline (10 U/mL heparin), followed by 4% paraformaldehyde in 0.1 M phosphate buffer (pH 7.4). Brains were postfixed overnight, delipidated with CUBIC-L (10 wt% *N*-butyldiethanolamine and 10 wt% Triton X-100), immunostained with anti-c-Fos antibody (clone 2H2; ab208942, Abcam) labeled with HiLyte Fluor™ 647 Labeling Kit - NH_2_ (Dojindo, Kumamoto, Japan, LK15), dehydrated in a graded series of methanol, and incubated in a 1:2(v/v) mixture of benzyl alcohol and benzyl benzoate (BABB) for refractive index matching. Cleared brains were imaged using light-sheet fluorescence microscopy (MVX10-LS, Evident; XY pixel size, 6.61 μm; Z-step, 10 μm; or UltraMicroscope Blaze, Miltenyi Biotec; XY pixel size, 5.91 μm; Z-step, 11.4 μm). Autofluorescence signals (488 nm excitation) were used for registration to the Allen Mouse Brain Common Coordinate Framework. c-Fos signals were detected and binarized using PHILOW, a deep learning-based algorithm (*27*), trained on five manually annotated sections per sample covering the medial prefrontal cortex, hippocampus, and striatum. Regional total signals were normalized so that their sum across all brain regions was equal across mice and then divided by regional voxel counts to obtain normalized mean c-Fos signal intensity. Detailed procedures are provided in Supplementary Materials and Methods.

### Lithium treatment

Lithium chloride (LiCl) treatment was performed as previously described (48), with modifications. Male and female Alox12/15 KO mice were assigned to control (n = 7) or LiCl-treated groups (n = 9). The LiCl concentration and treatment duration were determined based on plasma lithium concentrations measured in a preliminary experiment. LiCl was administered in drinking water (900 mg/L) throughout the experiment, beginning 7 days before the open field and elevated plus maze tests. Two days after behavioral testing, mice were deeply anesthetized with isoflurane, and blood was collected by cardiac puncture. Plasma lithium concentrations were measured using a colorimetric assay (SRL Inc., Tokyo, Japan) and were 1.59 ± 0.51 mEq/L in the LiCl-treated group.

### Intracerebral infusion of lipid mediators

Cannula implantation and intracerebral infusion were performed as previously described (*57*), with minor modifications. Nine-week-old male C57BL/6N mice were anesthetized with 2% isoflurane and placed in a stereotaxic apparatus (Stoelting, Wood Dale, IL, USA). A double-guide cannula (Unique Medical, Tokyo, Japan) was implanted bilaterally into the NAc (1.5 mm anterior, 0.9 mm lateral, and 4.0 mm ventral to bregma), based on a mouse brain atlas (*58*). After 1 week of recovery, mice received bilateral NAc infusions of 100 μM 12(S)-HETE (Cat. No. 34570, Cayman Chemical, Ann Arbor, MI, USA), 12(S)-HEPE (Cat. No. 32550, Cayman Chemical), 14(S)-HDHA (Cat. No. 15253, Cayman Chemical) or vehicle at 500 nL for each side, followed by the forced swim test 30 min later. Lipid mediators supplied in ethanol were dried using a SpeedVac concentrator and dissolved in PBS immediately before infusion. Histological examination confirmed cannula placement within the NAc in all mice.

### Statistical analysis

Data are presented as mean ± SEM unless otherwise indicated. Statistical analyses were performed using Prism 11.1 (GraphPad Software, San Diego, CA, USA) or R (R Foundation for Statistical Computing, Vienna, Austria). P < 0.05 was considered statistically significant, whereas P < 0.1 was considered a trend. Comparisons between two groups were performed using unpaired t tests, with Welch’s correction for unequal variances. One-way or two-way ANOVA was used for data with one or two independent variables, respectively. For nested measurements from the same mouse, linear mixed-effects models with mouse as a random effect were used. When the overall ANOVA or mixed-effects model was significant, post hoc comparisons were performed using Fisher’s LSD test. Outliers were identified using the ROUT method (Q = 1%) and excluded as documented in Data file S1. Correlations were assessed using Pearson’s correlation test. For whole-brain c-Fos mapping, regional differences were assessed using unpaired t tests without multiple-comparison correction for exploratory identification of candidate brain regions. For scRNA-seq data, differences in cell-type and subtype proportions were assessed using the propeller method, with Benjamini-Hochberg-adjusted P values (FDR) < 0.05 considered significant. Differential gene expression was assessed by pseudobulk analysis using DESeq2, with adjusted P < 0.05 considered significant. Individual cell-type proportions and BCR repertoire metrics were log10-transformed and compared between genotypes using unpaired t tests, with mice as biological replicates. Ligand-receptor interactions predicted by CellChat were assessed using permutation tests (100 permutations; P < 0.05). All statistical results are summarized in Data file S2.

## Acknowledgments

We thank Akemi Ando, Misako Takizawa, Kaori Yamabe, and Mikiko Suzuki for secretarial assistance; Hiroko Iwamura, Yumika Motooka, Masahiro Yamabe, Xuemei Zhang, Tom Kouki, Megumi Yatabe, Yumie Koshidaka, Mayumi Adachi, Yuko Yanagibashi, and Shoko Hongo for technical assistance; the NGS core facility at the Research Institute for Microbial Diseases of The University of Osaka for the sequencing and data analysis; and the Biomedical Center at the Institute of Science Tokyo for access to shared research equipment.

## Data and materials availability

The data supporting the findings of this study are available from the corresponding author upon reasonable request.

## Author contributions

H.N., S.K., T.Fut., and T.Fur. conceived and designed the study. I.H., H.N., S.A., G.C., H.F., and S.K. conducted the main animal experiments and analyzed the data. I.H., H.N., S.A., and M.Shi. performed lipidomic analyses. I.H. and H.N. performed single-cell RNA sequencing and data analysis. I.H., H.N., W.Q., S.S., Y.H., H.U., and K.Tai. performed whole-brain clearing and c-Fos mapping analyses. S.A., M.I., M.Sun., H.E., and S.K. generated Alox12 KO mice. Y.I. and M.A. provided Alox12/15 KO mice. Y.K. supervised bone marrow handling procedures. K.F. and K.Tak. conducted the comprehensive behavioral test battery. K.H. and H.K. collected clinical samples. H.N. and T.Fur. supervised the study and wrote the manuscript.

---

**Fig. S1.**
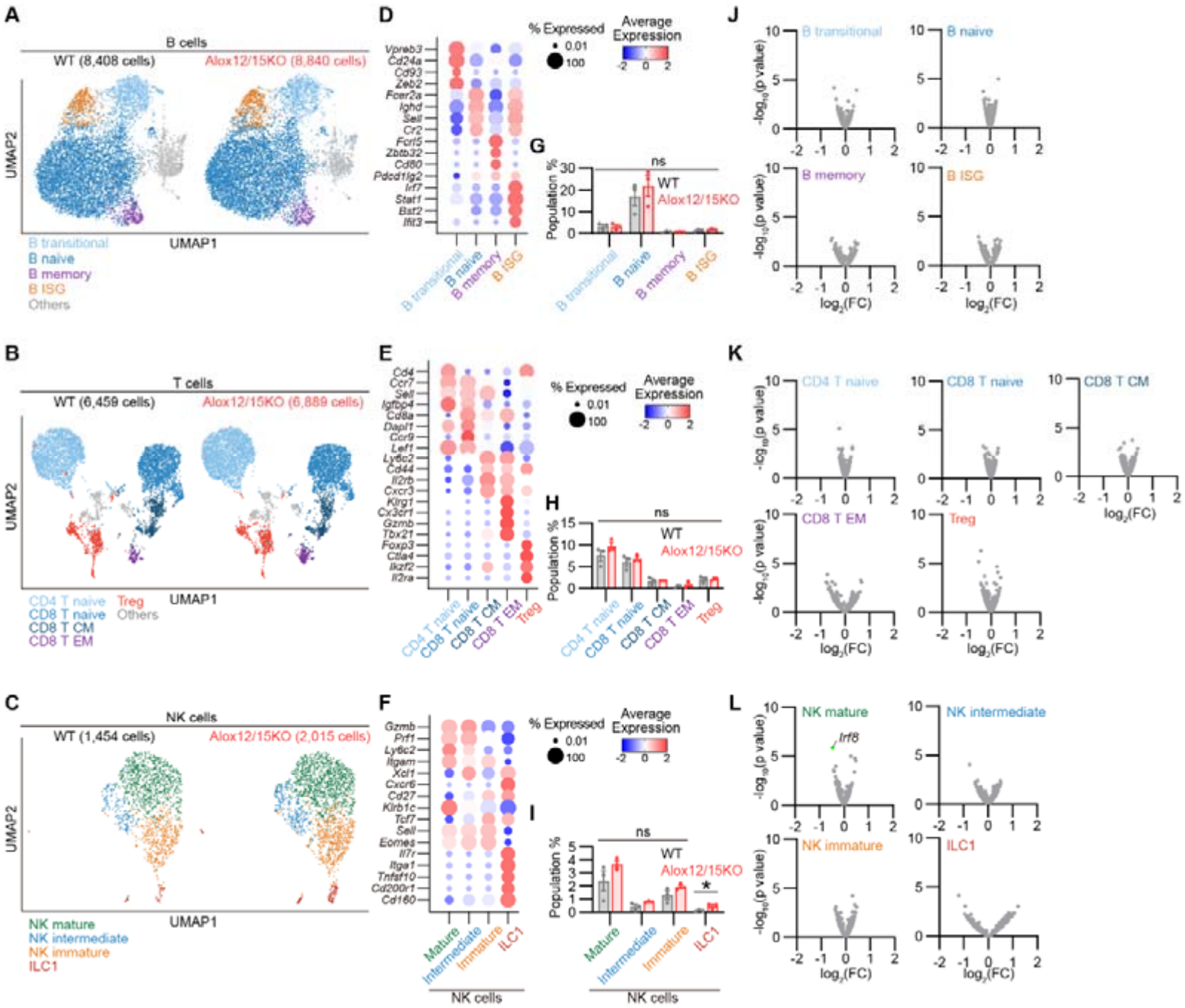
Subclustering and differential gene expression analysis of B cells, T cells, and NK cells in WT and Alox12/15 KO mice. (A-F) UMAPs of re-clustered B cells (A; WT, 8,408; KO, 8,840 cells), T cells (B; WT, 6,549; KO, 6,889), and NK cells (C; WT, 1,454; KO, 2,015) from the dataset in Fig. 4, annotated by subtype markers (D-F). ISG, interferon-stimulated gene; CM, central memory; EM, effector memory; Treg, regulatory T cells. Unassigned cells in (A) and (B) are shown as Others. (G-I) Subtype frequencies. (J-L) Volcano plots comparing KO and WT gene expression in each subtype; downregulated genes (adjusted P<0.05) are purple. Dots represent individual mice; data are mean ± SEM. *P<0.05. See also Materials and Methods and Data Files S1 and S2.

**Fig. S2.**
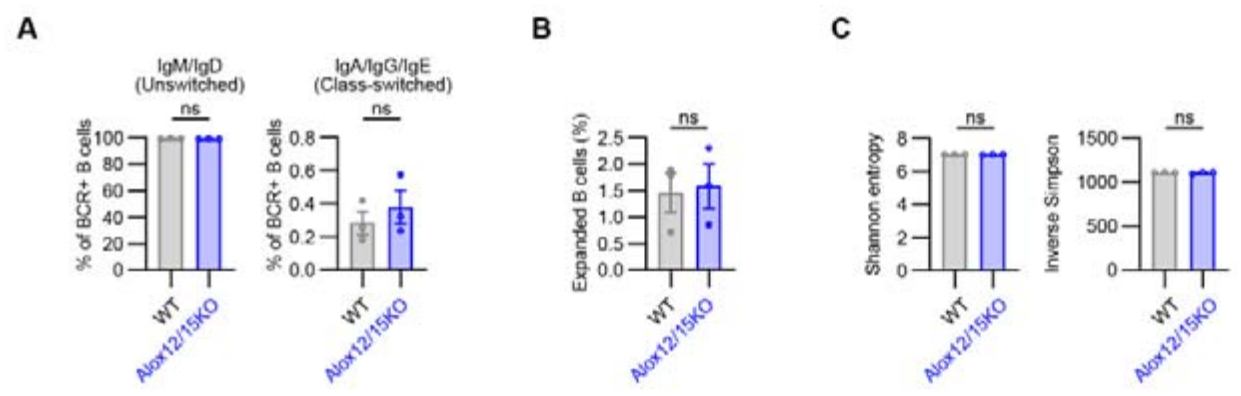
BCR repertoire features of circulating B cells in WT and Alox12/15 KO mice. BCR sequences were obtained from the scRNA-seq dataset shown in Fig. 4. Only productive contigs were analyzed. Cells carrying two or more productive IGH chains with different CDR3 sequences were excluded, and the IGH chain with the highest UMI count was assigned to each remaining cell. Clonotypes were defined separately for each mouse. (A) Percentages of BCR+ B cells expressing unswitched (IgM or IgD; left) or class-switched (IgA, IgG, or IgE; right) isotypes, identified from the IGH constant region. (B) Percentage of clonally expanded B cells, defined as BCR+ B cells belonging to clonotypes comprising two or more cells within the same mouse. (C) BCR repertoire diversity assessed by Shannon entropy (left) and the inverse Simpson index (right), calculated after random downsampling to 1,117 BCR+ B cells per mouse (100 iterations). Each dot represents one mouse; data are mean ± SEM. ns, not significant. See also Materials and Methods and Data Files S1 and S2.

**Fig. S3.**
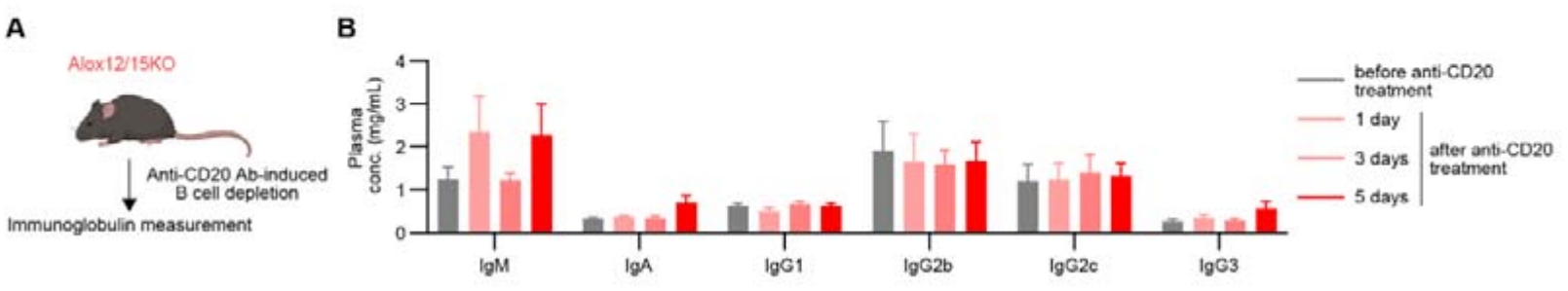
Plasma immunoglobulin levels after anti-CD20 antibody treatment in Alox12/15 KO mice. (A) Study design. Alox12/15 KO mice received a single administration of anti-CD20 antibody for B cell depletion, followed by measurement of plasma immunoglobulin levels. (B) Plasma concentrations of IgM, IgA, IgG1, IgG2b, IgG2c, and IgG3 before (gray) and at 1, 3, and 5 days after (red, light to dark) anti-CD20 antibody treatment. Data are mean ± SEM (n = 4 before treatment and at day 1; n = 5 at days 3 and 5). See also Materials and Methods and Data File S1.

