## Supplementary Tables for "Roles of 12-lipoxygenase-associated lipid mediators in mood disorders and peripheral immune regulation of emotional behavior"

| 1^st^ cohort | HC | MDD | BD | SZ |
| --- | --- | --- | --- | --- |
| Sample size | 25 | 25 | 25 | 25 |
| Sex, M/F | 13/12 | 12/13 | 13/12 | 13/12 |
| Age | 41.2±9.60 | 39.68±9.59 | 41.2±10.31 | 39.52±10.15 |
| Medication-free |  | 5 | 2 | 5 |
| HAMD-17 |  | 20.6±7.66 | 17.4±7.38 |  |
| HAMD-21 |  | 22.08±8.34 | 18.68±8.07 |  |
| MADRS |  | 28.87±10.6 | 25.57±11.59 |  |
| YMRS |  |  | 5.21±7.25 |  |
| PANSS Positive |  |  |  | 19±6.41 |
| PANSS Negative |  |  |  | 21.88±5.75 |
| PANSS Total |  |  |  | 41.32±11.5 |

**Table S1. Demographic and clinical characteristics of participants in cohort 1.** Plasma samples from healthy controls (HC) and patients with major depressive disorder (MDD), bipolar disorder (BD), or schizophrenia (SZ) were obtained from the Biobank of the National Center of Neurology and Psychiatry (NCNP). Continuous variables are presented as mean ± SD. Medication-free denotes the number of patients not receiving psychotropic medication at the time of blood sampling. HAMD-17 and HAMD-21, 17- and 21-item versions of the Hamilton Depression Rating Scale, respectively; MADRS, Montgomery-Åsberg Depression Rating Scale; YMRS, Young Mania Rating Scale; PANSS, Positive and Negative Syndrome Scale.

| 2^nd^ cohort | HC | BD |
| --- | --- | --- |
| Sample size | 29 | 39 |
| Sex, M/F | 14/15 | 21/18 |
| Age | 45.21±11.64 | 45.56±12.19 |
| Medication-free |  | 11 |
| HAMD-17 |  | 11.21±7.48 |
| HAMD-21 |  | 11.97±7.58 |
| YMRS |  | 4.1±6.92 |

**Table S2. Demographic and clinical characteristics of participants in cohort 2.** Plasma samples were obtained from an independent cohort of healthy controls (HC) and patients with bipolar disorder (BD). Continuous variables are presented as mean ± SD. Medication-free denotes the number of patients not receiving psychotropic medication at the time of blood sampling. Other abbreviations are defined in the legend for Table S1.

|  |  | **Alox12 KO** | | | **Alox12/15 KO** | | |
| --- | --- | --- | --- | --- | --- | --- | --- |
| **Test** | **Full name** | **male batch 1** | **male batch 2** | **female** | **male batch 1** | **male batch 2** | **female** |
| n (WT / KO) |  | 20 / 20 | 20 / 20 | 20 / 20 | 20 / 19 | 20 / 20 | 18 / 22 |
| GHNS | General health and neurological screen | 10-11^a^ | 10-11 | 10-11 | 10-11 | 10-11 | 10-11 |
| LD | Light/dark transition test | 11 | 11 | 10-11 | 11 | 11 | 11 |
| OF | Open field test | 11-12 | - | 11 | 11-12 | 11-12 | 12-13 |
| EP | Elevated plus maze test | 11-12 | 11 | 11 | 12 | - | 13 |
| HP | Hot plate test | 12 | - | 11-12 | 12 | 11-12 | 13 |
| SI | Social interaction test | 12 | - | 11-12 | 12-13 | - | 13 |
| RR | Rotarod test | 12-13 | - | 12 | 12-13 | - | 13-14 |
| CSI | Crawley's sociability and social novelty preference test | 13 | 13-14 | 14 | 13-14, 24-25^b^ | 12 | 14 |
| PPI | Startle response / prepulse inhibition test | 13 | - | 14-15 | 14 | - | 14 |
| PS | Porsolt forced swim test | 13-14 | - | 14-15 | 14-15 | 15 | 14-15 |
| NBT | Nest building test | 15 | - | 39 | 20 | - | 18 |
| SP | Sucrose preference test | 16-19 | - | 39-42 | 20-23 | 23-26 | 18-21 |
| PaS | Pattern separation test | 25 | 24-25 | 25 | 26 | - | 24-25 |
| OLT | Object location test | 26-27 | 27-28 | 26-27 | 26-27 | - | 25-26 |
| FZ (D1) | Fear conditioning, conditioning | 27-28 | 28-29 | 28 | 27 | 28 | 27 |
| FZ (D2) | Fear conditioning, contextual and cued test | 27-28 | 29 | 28-29 | 27-28 | 28-29 | 27-28 |
| FZ (D30/31) | Fear conditioning, remote memory test | 31-32 | 33 | 32-33 | 31-32 | 32-33 | 31-32 |
| HCSI | Home cage social interaction monitoring | 34-35 | - | 43-44 | 32-33 | 33-35 | 31-33 |

**Table S3. Schedule of the comprehensive behavioral test battery.** Numbers indicate the age of mice (in weeks) at the time of each test in each cohort of Alox12 KO and Alox12/15 KO mice. Sample sizes are shown as wild-type (WT) / knockout (KO) mice. -, not performed. ᵃThe grip strength test was repeated at 14 weeks of age. ᵇThe CSI test was repeated at 24-25 weeks of age, and data from the latter test were used for analysis.

**Male**

|  |  | **Alox12 KO** | | | **Alox12/15 KO** | | |
| --- | --- | --- | --- | --- | --- | --- | --- |
| **Category** | **Metric** | **WT** | **Alox12 KO** | **P** | **WT** | **Alox12/15 KO** | **P** |
| ***Comprehensive battery*** | | | | | | | |
| General Health and Neurological Screening | Rectal Temperature (degC) | 36.6 ± 0.138 (n=40) | 36.6 ± 0.112 (n=40) | 0.737 | 36.8 ± 0.213 (n=40) | 36.7 ± 0.195 (n=40) | 0.843 |
|  | Body Weight (g) | 25.7 ± 0.369 (n=40) | 26.1 ± 0.378 (n=40) | 0.439 | 26.8 ± 0.374 (n=40) | 26.8 ± 0.416 (n=40) | 0.973 |
|  | Wire Hang (s) | 14.5 ± 2.97 (n=40) | 14.4 ± 2.96 (n=40) | 0.984 | 10.8 ± 2.23 (n=40) | 9.01 ± 2.42 (n=39) | 0.581 |
|  | Grip Strength | 0.989 ± 0.029 (n=40) | 0.948 ± 0.026 (n=40) | 0.296 | 0.784 ± 0.034 (n=40) | 0.767 ± 0.037 (n=39) | 0.734 |
| Light/Dark Transition Test | Light Distance (cm) | 596 ± 22.3 (n=40) | 527 ± 31.2 (n=40) | 0.074 | 630 ± 27.0 (n=38) | 559 ± 33.7 (n=38) | 0.104 |
|  | Dark Distance (cm) | 1,182 ± 31.1 (n=40) | 1,186 ± 42.6 (n=40) | 0.947 | 1,330 ± 30.0 (n=38) | 1,398 ± 37.3 (n=38) | 0.157 |
|  | Light Stay Time (s) | 164 ± 7.76 (n=40) | 141 ± 8.23 (n=40) | 0.038* | 160 ± 6.54 (n=38) | 133 ± 8.20 (n=38) | 0.012* |
|  | Dark Stay Time (s) | 440 ± 7.72 (n=40) | 465 ± 8.04 (n=40) | 0.027* | 444 ± 6.83 (n=38) | 472 ± 7.89 (n=38) | 0.008** |
|  | Transitions | 24.8 ± 1.31 (n=40) | 24.1 ± 1.82 (n=40) | 0.764 | 27.6 ± 1.47 (n=38) | 29.7 ± 2.06 (n=38) | 0.415 |
|  | Latency (s) | 123 ± 15.4 (n=40) | 130 ± 18.7 (n=40) | 0.752 | 93.8 ± 10.2 (n=38) | 96.6 ± 13.9 (n=38) | 0.873 |
| Open Field Test | Total Distance (cm) | 8,471 ± 468 (n=20) | 8,144 ± 686 (n=20) | 0.697 | 10,618 ± 527 (n=40) | 11,232 ± 598 (n=39) | 0.443 |
|  | Vertical Activity (counts) | 942 ± 106 (n=20) | 848 ± 115 (n=20) | 0.552 | 1,096 ± 99.4 (n=40) | 785 ± 80.2 (n=39) | 0.017* |
|  | Center Time (%) | 26.6 ± 2.59 (n=20) | 23.5 ± 3.35 (n=20) | 0.479 | 30.4 ± 2.18 (n=40) | 24.1 ± 2.10 (n=39) | 0.043* |
|  | Stereotypic Counts | 11,169 ± 627 (n=20) | 9,685 ± 789 (n=20) | 0.149 | 12,115 ± 536 (n=40) | 10,999 ± 545 (n=39) | 0.148 |
| Elevated Plus Maze | Total Distance (cm) | 1,595 ± 47.6 (n=40) | 1,610 ± 62.9 (n=40) | 0.855 | 1,801 ± 68.4 (n=20) | 1,641 ± 66.1 (n=19) | 0.101 |
|  | Open Arm Stay Time (%) | 7.47 ± 1.07 (n=40) | 5.23 ± 0.843 (n=40) | 0.105 | 6.74 ± 1.14 (n=20) | 6.82 ± 1.02 (n=19) | 0.958 |
|  | Total Entries | 36.6 ± 1.35 (n=40) | 36.1 ± 1.72 (n=40) | 0.793 | 40.0 ± 1.92 (n=20) | 36.9 ± 1.80 (n=19) | 0.254 |
|  | Open Arm Entries (%) | 25.3 ± 1.74 (n=40) | 22.2 ± 1.97 (n=40) | 0.247 | 25.0 ± 2.34 (n=20) | 28.7 ± 2.19 (n=19) | 0.256 |
| Hot Plate Test | Latency (s) | 6.25 ± 0.342 (n=20) | 6.18 ± 0.423 (n=20) | 0.905 | 6.92 ± 0.320 (n=40) | 6.50 ± 0.259 (n=39) | 0.313 |
| Rotarod Test | Trial 1 (s) | 51.5 ± 7.18 (n=20) | 63.2 ± 10.6 (n=20) | 0.367 | 82.8 ± 12.6 (n=20) | 78.1 ± 12.4 (n=19) | 0.792 |
|  | Trial 2 (s) | 60.4 ± 7.07 (n=20) | 66.4 ± 8.42 (n=20) | 0.588 | 86.3 ± 6.71 (n=20) | 102 ± 13.5 (n=19) | 0.306 |
|  | Trial 3 (s) | 75.8 ± 7.44 (n=20) | 71.5 ± 12.2 (n=20) | 0.762 | 97.5 ± 10.0 (n=20) | 108 ± 13.6 (n=19) | 0.539 |
|  | Trial 4 (s) | 106 ± 11.4 (n=20) | 83.6 ± 13.4 (n=20) | 0.220 | 112 ± 13.5 (n=20) | 142 ± 15.9 (n=19) | 0.163 |
|  | Trial 5 (s) | 103 ± 9.35 (n=20) | 91.6 ± 14.8 (n=20) | 0.503 | 112 ± 9.23 (n=20) | 130 ± 16.0 (n=19) | 0.336 |
|  | Trial 6 (s) | 103 ± 13.7 (n=20) | 97.8 ± 17.4 (n=20) | 0.805 | 109 ± 12.0 (n=20) | 142 ± 14.3 (n=19) | 0.083 |
|  | Trial 7 (s) | 123 ± 13.3 (n=20) | 109 ± 18.5 (n=20) | 0.551 | 124 ± 10.7 (n=20) | 154 ± 14.9 (n=19) | 0.112 |
|  | Trial 8 (s) | 116 ± 13.9 (n=20) | 114 ± 16.3 (n=20) | 0.912 | 139 ± 16.0 (n=20) | 140 ± 16.7 (n=19) | 0.960 |
|  | Trial 9 (s) | 130 ± 13.6 (n=20) | 106 ± 14.5 (n=20) | 0.236 | 138 ± 15.0 (n=20) | 151 ± 18.5 (n=19) | 0.581 |
| Crawley Social Interaction (Session 1) | Total Distance (cm) | 2,080 ± 83.2 (n=39) | 1,807 ± 76.0 (n=39) | 0.018* | 2,435 ± 108 (n=40) | 2,552 ± 106 (n=39) | 0.443 |
|  | Average Speed (cm/s) | 3.47 ± 0.139 (n=39) | 3.01 ± 0.127 (n=39) | 0.018* | 6.02 ± 0.269 (n=40) | 6.32 ± 0.264 (n=39) | 0.435 |
|  | Time near Stranger Cage (s) | 183 ± 10.1 (n=39) | 162 ± 15.3 (n=39) | 0.255 | 157 ± 12.4 (n=40) | 138 ± 9.22 (n=39) | 0.207 |
|  | Time near Empty Cage (s) | 88.8 ± 9.58 (n=39) | 88.8 ± 12.2 (n=39) | 0.999 | 80.4 ± 9.48 (n=40) | 92.4 ± 8.31 (n=39) | 0.344 |
|  | Entries into Stranger Cage | 10.8 ± 0.615 (n=39) | 8.95 ± 0.754 (n=39) | 0.062 | 12.8 ± 0.761 (n=40) | 12.2 ± 0.895 (n=39) | 0.629 |
|  | Entries into Empty Cage | 7.79 ± 0.429 (n=39) | 6.62 ± 0.488 (n=39) | 0.073 | 8.78 ± 0.606 (n=40) | 10.2 ± 0.624 (n=39) | 0.117 |
|  | Nose Contact Count with Stranger | 40.6 ± 2.98 (n=19) | 37.0 ± 3.61 (n=19) | 0.450 | 31.0 ± 3.80 (n=20) | 30.6 ± 3.41 (n=20) | 0.938 |
|  | Nose Contact Count with Empty | 20.9 ± 2.03 (n=19) | 22.1 ± 1.93 (n=19) | 0.668 | 17.5 ± 2.18 (n=20) | 17.9 ± 1.73 (n=20) | 0.886 |
|  | Time in Stranger Chamber (s) | 322 ± 13.8 (n=39) | 312 ± 19.8 (n=39) | 0.689 | 303 ± 17.6 (n=40) | 280 ± 13.8 (n=39) | 0.299 |
|  | Time in Center Chamber (s) | 68.9 ± 7.23 (n=39) | 71.0 ± 8.10 (n=39) | 0.848 | 81.3 ± 6.98 (n=40) | 74.9 ± 7.88 (n=39) | 0.543 |
|  | Time in Empty Chamber (s) | 209 ± 11.7 (n=39) | 217 ± 19.1 (n=39) | 0.735 | 216 ± 15.9 (n=40) | 246 ± 13.7 (n=39) | 0.160 |
|  | Entries into Stranger Chamber | 5.82 ± 0.477 (n=39) | 4.72 ± 0.380 (n=39) | 0.075 | 7.58 ± 0.633 (n=40) | 8.36 ± 0.537 (n=39) | 0.349 |
|  | Entries into Center Chamber | 11.0 ± 0.879 (n=39) | 8.97 ± 0.704 (n=39) | 0.076 | 14.9 ± 1.22 (n=40) | 16.0 ± 1.04 (n=39) | 0.476 |
|  | Entries into Empty Chamber | 5.69 ± 0.417 (n=39) | 4.74 ± 0.363 (n=39) | 0.090 | 7.95 ± 0.596 (n=40) | 8.21 ± 0.536 (n=39) | 0.752 |
|  | Nose Contact Duration with Stranger (s) | 112 ± 11.8 (n=19) | 112 ± 16.2 (n=19) | 1.000 | 107 ± 14.0 (n=20) | 99.1 ± 9.34 (n=20) | 0.647 |
|  | Nose Contact Duration with Empty (s) | 36.8 ± 3.26 (n=19) | 41.1 ± 5.80 (n=19) | 0.515 | 35.6 ± 6.00 (n=20) | 31.0 ± 3.41 (n=20) | 0.504 |
|  | Preference Ratio | 0.676 ± 0.027 (n=39) | 0.643 ± 0.035 (n=39) | 0.459 | 0.653 ± 0.034 (n=40) | 0.606 ± 0.028 (n=39) | 0.292 |
| Crawley Social Interaction (Session 2) | Total Distance (cm) | 2,111 ± 82.5 (n=40) | 1,849 ± 78.4 (n=40) | 0.024* | 2,331 ± 100.0 (n=40) | 2,344 ± 108 (n=39) | 0.931 |
|  | Average Speed (cm/s) | 3.52 ± 0.138 (n=40) | 3.08 ± 0.131 (n=40) | 0.025* | 5.66 ± 0.283 (n=40) | 5.83 ± 0.267 (n=39) | 0.671 |
|  | Time near Stranger Cage (s) | 145 ± 11.4 (n=40) | 104 ± 9.57 (n=40) | 0.007** | 147 ± 15.3 (n=40) | 127 ± 11.2 (n=39) | 0.290 |
|  | Time near Familiar Cage (s) | 98.9 ± 7.11 (n=40) | 120 ± 14.2 (n=40) | 0.181 | 115 ± 12.4 (n=40) | 111 ± 11.2 (n=39) | 0.792 |
|  | Entries into Stranger Cage | 10.2 ± 0.600 (n=40) | 7.45 ± 0.549 (n=40) | 0.001** | 10.8 ± 0.716 (n=40) | 10.7 ± 0.628 (n=39) | 0.931 |
|  | Entries into Familiar Cage | 8.75 ± 0.575 (n=40) | 7.00 ± 0.504 (n=40) | 0.025* | 9.88 ± 0.642 (n=40) | 9.15 ± 0.726 (n=39) | 0.458 |
|  | Nose Contact Count with Stranger | 33.2 ± 3.55 (n=20) | 24.3 ± 2.34 (n=20) | 0.043* | 30.0 ± 4.05 (n=20) | 24.8 ± 3.29 (n=20) | 0.325 |
|  | Nose Contact Count with Familiar | 21.6 ± 1.85 (n=20) | 29.8 ± 3.89 (n=20) | 0.063 | 24.4 ± 3.62 (n=20) | 20.8 ± 2.38 (n=20) | 0.411 |
|  | Time in Stranger Chamber (s) | 296 ± 14.1 (n=40) | 238 ± 14.4 (n=40) | 0.005** | 292 ± 16.5 (n=40) | 295 ± 16.7 (n=39) | 0.901 |
|  | Time in Center Chamber (s) | 61.2 ± 5.92 (n=40) | 72.7 ± 7.82 (n=40) | 0.245 | 70.3 ± 7.77 (n=40) | 66.3 ± 6.03 (n=39) | 0.689 |
|  | Time in Familiar Chamber (s) | 243 ± 14.9 (n=40) | 290 ± 16.7 (n=40) | 0.039* | 238 ± 17.5 (n=40) | 239 ± 15.8 (n=39) | 0.966 |
|  | Entries into Stranger Chamber | 5.73 ± 0.433 (n=40) | 5.15 ± 0.423 (n=40) | 0.345 | 6.85 ± 0.545 (n=40) | 7.28 ± 0.585 (n=39) | 0.590 |
|  | Entries into Center Chamber | 10.5 ± 0.813 (n=40) | 9.98 ± 0.811 (n=40) | 0.633 | 13.4 ± 1.12 (n=40) | 13.9 ± 1.19 (n=39) | 0.750 |
|  | Entries into Familiar Chamber | 5.30 ± 0.396 (n=40) | 5.45 ± 0.399 (n=40) | 0.790 | 7.03 ± 0.586 (n=40) | 7.13 ± 0.631 (n=39) | 0.905 |
|  | Nose Contact Duration with Stranger (s) | 67.7 ± 8.89 (n=20) | 56.5 ± 5.04 (n=20) | 0.279 | 78.6 ± 14.0 (n=20) | 55.2 ± 7.41 (n=20) | 0.147 |
|  | Nose Contact Duration with Familiar (s) | 43.9 ± 5.74 (n=20) | 68.9 ± 9.66 (n=20) | 0.032* | 62.7 ± 8.60 (n=20) | 51.8 ± 5.62 (n=20) | 0.297 |
|  | Preference Ratio | 0.578 ± 0.029 (n=40) | 0.498 ± 0.034 (n=40) | 0.077 | 0.545 ± 0.053 (n=20) | 0.558 ± 0.042 (n=20) | 0.849 |
| Prepulse Inhibition | Startle Amplitude at 110dB | 1.85 ± 0.166 (n=20) | 1.85 ± 0.187 (n=20) | 0.976 | 1.46 ± 0.143 (n=20) | 1.51 ± 0.168 (n=18) | 0.835 |
|  | Startle Amplitude at 120dB | 2.65 ± 0.193 (n=20) | 2.69 ± 0.239 (n=20) | 0.901 | 2.13 ± 0.163 (n=20) | 2.08 ± 0.183 (n=18) | 0.836 |
|  | Prepulse Inhibition 74-110dB (%) | 6.75 ± 5.79 (n=20) | 10.4 ± 6.84 (n=20) | 0.683 | 16.5 ± 4.58 (n=20) | 14.0 ± 3.61 (n=18) | 0.678 |
|  | Prepulse Inhibition 78-110dB (%) | 27.3 ± 4.49 (n=20) | 30.1 ± 4.95 (n=20) | 0.677 | 26.8 ± 4.25 (n=20) | 25.8 ± 4.64 (n=18) | 0.863 |
|  | Prepulse Inhibition 74-120dB (%) | 17.6 ± 3.86 (n=20) | 15.5 ± 3.59 (n=20) | 0.693 | 11.3 ± 2.65 (n=20) | 6.59 ± 5.39 (n=18) | 0.424 |
|  | Prepulse Inhibition 78-120dB (%) | 22.8 ± 4.32 (n=20) | 23.6 ± 4.04 (n=20) | 0.896 | 20.3 ± 3.67 (n=20) | 18.2 ± 5.18 (n=18) | 0.739 |
| Porsolt Forced Swim Test | Day 1 Distance (cm) | 926 ± 55.1 (n=20) | 906 ± 51.7 (n=20) | 0.796 | 1,117 ± 53.1 (n=40) | 1,126 ± 44.6 (n=39) | 0.907 |
|  | Day 1 Immobility (%) | 45.3 ± 2.97 (n=20) | 48.5 ± 2.56 (n=20) | 0.419 | 34.7 ± 2.01 (n=40) | 36.7 ± 1.96 (n=39) | 0.486 |
|  | Day 2 Distance (cm) | 590 ± 28.0 (n=20) | 604 ± 45.7 (n=20) | 0.800 | 714 ± 51.0 (n=40) | 808 ± 42.1 (n=38) | 0.160 |
|  | Day 2 Immobility (%) | 53.5 ± 2.95 (n=20) | 50.6 ± 3.98 (n=20) | 0.551 | 50.0 ± 2.66 (n=40) | 47.6 ± 2.19 (n=38) | 0.500 |
| Pattern Separation Test | Day 1 Distance, First 3 min (cm), Same | 588 ± 47.3 (n=19) | 585 ± 34.7 (n=20) | 0.955 | 828 ± 60.2 (n=10) | 889 ± 86.1 (n=9) | 0.559 |
|  | Day 1 Distance, First 3 min (cm), Different | 600 ± 36.9 (n=20) | 600 ± 34.1 (n=20) | 0.999 | 782 ± 61.3 (n=10) | 833 ± 85.5 (n=10) | 0.629 |
|  | Day 2 Distance, First 3 min (cm), Same | 307 ± 34.3 (n=19) | 342 ± 28.4 (n=20) | 0.438 | 504 ± 35.8 (n=10) | 432 ± 53.6 (n=9) | 0.269 |
|  | Day 2 Distance, First 3 min (cm), Different | 449 ± 28.7 (n=20) | 407 ± 24.3 (n=20) | 0.267 | 621 ± 43.0 (n=10) | 683 ± 55.6 (n=10) | 0.384 |
|  | Day2/Day1 Distance Ratio (%), Same | 53.8 ± 5.73 (n=19) | 60.5 ± 5.17 (n=20) | 0.390 | 62.5 ± 4.74 (n=10) | 48.9 ± 4.86 (n=9) | 0.062 |
|  | Day2/Day1 Distance Ratio (%), Different | 76.5 ± 3.92 (n=20) | 70.8 ± 5.11 (n=20) | 0.384 | 81.9 ± 5.57 (n=10) | 85.1 ± 5.86 (n=10) | 0.702 |
| Object Location Test | Stay Time near Object in Familiar Location (s) | 154 ± 15.4 (n=39) | 201 ± 20.5 (n=40) | 0.072 | 129 ± 13.8 (n=20) | 125 ± 15.5 (n=19) | 0.849 |
|  | Stay Time near Object in Novel Location (s) | 178 ± 18.6 (n=39) | 151 ± 15.3 (n=40) | 0.265 | 192 ± 21.5 (n=20) | 220 ± 17.3 (n=19) | 0.321 |
|  | Stay Time Ratio (Novel / (Familiar+Novel)) | 0.519 ± 0.030 (n=39) | 0.443 ± 0.032 (n=40) | 0.088 | 0.597 ± 0.043 (n=20) | 0.644 ± 0.035 (n=19) | 0.410 |
| Fear Conditioning | Conditioning Distance (cm) | 958 ± 35.6 (n=39) | 954 ± 29.3 (n=40) | 0.929 | 1,036 ± 43.7 (n=40) | 1,120 ± 59.9 (n=39) | 0.261 |
|  | Conditioning Freezing (%) | 36.0 ± 1.89 (n=39) | 34.2 ± 1.62 (n=40) | 0.481 | 30.1 ± 1.86 (n=40) | 27.9 ± 2.29 (n=39) | 0.468 |
|  | Day 2 Context Distance (cm) | 266 ± 22.8 (n=39) | 278 ± 19.9 (n=40) | 0.681 | 274 ± 22.9 (n=40) | 349 ± 32.0 (n=39) | 0.058 |
|  | Day 2 Context Freezing (%) | 61.1 ± 2.66 (n=39) | 57.8 ± 2.16 (n=40) | 0.337 | 59.0 ± 2.88 (n=40) | 53.4 ± 3.35 (n=39) | 0.207 |
|  | Day 2 Cued Test, Pre-cue Distance (cm) | 263 ± 14.4 (n=39) | 277 ± 17.7 (n=40) | 0.563 | 257 ± 25.4 (n=40) | 286 ± 25.9 (n=39) | 0.437 |
|  | Day 2 Cued Test, Pre-cue Freezing (%) | 44.0 ± 2.41 (n=39) | 40.9 ± 2.43 (n=40) | 0.364 | 47.9 ± 3.53 (n=40) | 45.6 ± 3.05 (n=39) | 0.617 |
|  | Day 2 Cued Test, Cue Distance (cm) | 101 ± 8.88 (n=39) | 89.8 ± 8.95 (n=40) | 0.361 | 109 ± 9.89 (n=40) | 108 ± 11.5 (n=39) | 0.956 |
|  | Day 2 Cued Test, Cue Freezing (%) | 78.1 ± 2.09 (n=39) | 78.0 ± 1.97 (n=40) | 0.970 | 74.0 ± 2.24 (n=40) | 74.3 ± 2.01 (n=39) | 0.918 |
|  | Day 30 Context Distance (cm) | 147 ± 19.4 (n=38) | 227 ± 30.1 (n=40) | 0.032* | 231 ± 39.1 (n=40) | 236 ± 28.3 (n=39) | 0.910 |
|  | Day 30 Context Freezing (%) | 78.4 ± 1.94 (n=38) | 69.8 ± 2.50 (n=40) | 0.008** | 70.4 ± 3.62 (n=40) | 67.4 ± 3.26 (n=39) | 0.542 |
|  | Day 30 Cued Test, Pre-cue Distance (cm) | 139 ± 10.4 (n=38) | 155 ± 10.4 (n=40) | 0.297 | 136 ± 25.0 (n=40) | 141 ± 16.7 (n=39) | 0.870 |
|  | Day 30 Cued Test, Pre-cue Freezing (%) | 67.4 ± 2.32 (n=38) | 63.9 ± 2.33 (n=40) | 0.288 | 74.3 ± 3.09 (n=40) | 67.7 ± 3.29 (n=39) | 0.149 |
|  | Day 30 Cued Test, Cue Distance (cm) | 78.0 ± 8.77 (n=38) | 70.2 ± 9.73 (n=40) | 0.553 | 78.1 ± 11.5 (n=40) | 60.9 ± 7.68 (n=39) | 0.219 |
|  | Day 30 Cued Test, Cue Freezing (%) | 84.8 ± 1.85 (n=38) | 84.2 ± 2.04 (n=40) | 0.828 | 82.3 ± 2.73 (n=40) | 86.3 ± 1.67 (n=39) | 0.215 |
| Nest Building Test | Score | 4.40 ± 0.275 (n=20) | 4.20 ± 0.304 (n=20) | 0.629 | 4.20 ± 0.213 (n=20) | 4.21 ± 0.196 (n=19) | 0.971 |
| Sucrose Preference Test | 0.5% Sucrose Intake (ml) | 10.4 ± 0.336 (n=17) | 10.1 ± 0.436 (n=18) | 0.631 | 11.5 ± 0.456 (n=40) | 12.0 ± 0.391 (n=39) | 0.419 |
|  | 0.5% Water Intake (ml) | 6.46 ± 0.356 (n=17) | 6.24 ± 0.322 (n=18) | 0.651 | 5.61 ± 0.418 (n=40) | 4.52 ± 0.204 (n=39) | 0.022* |
|  | 0.5% Total Intake (ml) | 16.8 ± 0.430 (n=17) | 16.4 ± 0.294 (n=18) | 0.351 | 17.1 ± 0.391 (n=40) | 16.5 ± 0.329 (n=39) | 0.240 |
|  | 0.5% Preference (%) | 61.8 ± 1.70 (n=17) | 61.6 ± 2.07 (n=18) | 0.951 | 67.3 ± 2.11 (n=40) | 72.2 ± 1.38 (n=39) | 0.059 |
|  | 1.0% Sucrose Intake (ml) | 12.8 ± 0.595 (n=16) | 11.7 ± 0.480 (n=16) | 0.131 | 14.8 ± 0.488 (n=40) | 15.5 ± 0.486 (n=38) | 0.344 |
|  | 1.0% Water Intake (ml) | 5.43 ± 0.359 (n=16) | 5.94 ± 0.490 (n=16) | 0.411 | 3.28 ± 0.246 (n=40) | 2.67 ± 0.178 (n=38) | 0.047* |
|  | 1.0% Total Intake (ml) | 18.3 ± 0.451 (n=16) | 17.6 ± 0.504 (n=16) | 0.322 | 18.1 ± 0.501 (n=40) | 18.1 ± 0.431 (n=38) | 0.954 |
|  | 1.0% Preference (%) | 70.0 ± 2.10 (n=16) | 66.4 ± 2.42 (n=16) | 0.274 | 81.7 ± 1.29 (n=40) | 84.9 ± 1.04 (n=38) | 0.054 |
|  | 2.0% Sucrose Intake (ml) | 16.6 ± 0.564 (n=19) | 16.1 ± 0.568 (n=20) | 0.513 | 20.5 ± 0.871 (n=40) | 23.9 ± 1.09 (n=39) | 0.016* |
|  | 2.0% Water Intake (ml) | 2.06 ± 0.210 (n=19) | 2.68 ± 0.386 (n=20) | 0.171 | 1.77 ± 0.262 (n=40) | 1.38 ± 0.085 (n=39) | 0.166 |
|  | 2.0% Total Intake (ml) | 18.7 ± 0.480 (n=19) | 18.8 ± 0.484 (n=20) | 0.892 | 22.3 ± 0.734 (n=40) | 25.3 ± 1.06 (n=39) | 0.021* |
|  | 2.0% Preference (%) | 88.8 ± 1.22 (n=19) | 85.7 ± 1.94 (n=20) | 0.194 | 90.9 ± 2.12 (n=40) | 94.1 ± 0.452 (n=39) | 0.137 |
| Social Interaction Test | Total Duration of Contact (s) | 48.0 ± 4.55 (n=10) | 53.9 ± 5.04 (n=10) | 0.399 | 52.4 ± 5.45 (n=9) | 53.4 ± 3.89 (n=8) | 0.885 |
|  | Total Duration of Active Contact (s) | 11.4 ± 0.650 (n=10) | 12.4 ± 1.08 (n=10) | 0.403 | 15.5 ± 0.964 (n=9) | 14.4 ± 0.754 (n=8) | 0.400 |
|  | Mean Duration per Contact (s) | 1.21 ± 0.072 (n=10) | 1.29 ± 0.115 (n=10) | 0.563 | 1.06 ± 0.063 (n=9) | 1.15 ± 0.082 (n=8) | 0.370 |
|  | Number of Contacts | 39.2 ± 2.04 (n=10) | 42.3 ± 2.84 (n=10) | 0.388 | 49.0 ± 3.05 (n=9) | 46.9 ± 2.89 (n=8) | 0.623 |
|  | Distance Traveled | 2,602 ± 83.2 (n=10) | 2,755 ± 155 (n=10) | 0.398 | 3,285 ± 135 (n=9) | 3,301 ± 186 (n=8) | 0.944 |
| Home Cage Social Interaction | Mean Number of Particles, 24 h | 1.21 ± 0.024 (n=9) | 1.24 ± 0.018 (n=10) | 0.406 | 1.24 ± 0.021 (n=19) | 1.17 ± 0.013 (n=19) | 0.005** |
|  | Mean Number of Particles, Light Phase | 1.12 ± 0.016 (n=9) | 1.15 ± 0.021 (n=10) | 0.384 | 1.14 ± 0.014 (n=19) | 1.09 ± 0.008 (n=19) | 0.002** |
|  | Mean Number of Particles, Dark Phase | 1.30 ± 0.034 (n=9) | 1.32 ± 0.029 (n=10) | 0.555 | 1.35 ± 0.032 (n=19) | 1.25 ± 0.022 (n=19) | 0.023* |
|  | Activity Level, 24 h | 92,295 ± 9,986 (n=9) | 90,801 ± 8,467 (n=10) | 0.910 | 102,175 ± 7,201 (n=19) | 87,877 ± 4,537 (n=19) | 0.102 |
|  | Activity Level, Light Phase | 56,432 ± 5,864 (n=9) | 53,551 ± 4,041 (n=10) | 0.686 | 63,611 ± 4,174 (n=19) | 47,640 ± 2,948 (n=19) | 0.004** |
|  | Activity Level, Dark Phase | 128,157 ± 14,484 (n=9) | 128,051 ± 13,137 (n=10) | 0.996 | 140,739 ± 11,730 (n=19) | 128,114 ± 7,620 (n=19) | 0.373 |
| ***Follow-up tests*** | | | | | | | |
| Open Field Test | Total Distance (cm) | 3,854 ± 162 (n=12) | 3,661 ± 127 (n=20) | 0.357 | 3,495 ± 218 (n=9) | 3,355 ± 226 (n=8) | 0.662 |
|  | Center Time (%) | 19.1 ± 3.00 (n=12) | 15.3 ± 2.21 (n=20) | 0.318 | 11.9 ± 2.44 (n=9) | 6.79 ± 0.850 (n=8) | 0.082 |
| Elevated Plus Maze | Total Distance (cm) | 1,052 ± 64.3 (n=12) | 1,035 ± 46.3 (n=20) | 0.830 | 1,189 ± 73.2 (n=9) | 1,024 ± 94.0 (n=8) | 0.181 |
|  | Open Arm Stay Time (%) | 15.5 ± 4.11 (n=12) | 15.5 ± 2.11 (n=20) | 0.999 | 22.4 ± 3.27 (n=9) | 9.20 ± 2.25 (n=8) | 0.006** |
|  | Open Arm Entries | 14.6 ± 1.88 (n=12) | 17.0 ± 2.10 (n=20) | 0.449 | 13.6 ± 1.82 (n=9) | 11.1 ± 2.24 (n=8) | 0.409 |
| Novelty-Suppressed Feeding Test | Latency to Feed (s) | 235 ± 92.5 (n=5) | 265 ± 81.4 (n=7) | 0.813 | 231 ± 23.1 (n=9) | 456 ± 62.8 (n=8) | 0.003** |
|  | Home-Cage Food Consumption (g) | 0.640 ± 0.081 (n=5) | 0.486 ± 0.051 (n=7) | 0.120 | 0.433 ± 0.037 (n=9) | 0.400 ± 0.033 (n=8) | 0.517 |

**Female**

|  |  | **Alox12 KO** | | | **Alox12/15 KO** | | |
| --- | --- | --- | --- | --- | --- | --- | --- |
| **Category** | **Metric** | **WT** | **Alox12 KO** | **P** | **WT** | **Alox12/15 KO** | **P** |
| ***Comprehensive battery*** | | | | | | | |
| General Health and Neurological Screening | Rectal Temperature (degC) | 36.7 ± 0.117 (n=20) | 36.7 ± 0.124 (n=20) | 0.907 | 36.8 ± 0.128 (n=18) | 36.8 ± 0.108 (n=22) | 0.902 |
|  | Body Weight (g) | 21.7 ± 0.278 (n=20) | 21.1 ± 0.423 (n=20) | 0.224 | 21.5 ± 0.296 (n=18) | 22.7 ± 0.342 (n=22) | 0.015* |
|  | Wire Hang (s) | 33.4 ± 5.04 (n=20) | 40.4 ± 4.52 (n=20) | 0.304 | 9.41 ± 2.57 (n=18) | 9.30 ± 1.96 (n=22) | 0.972 |
|  | Grip Strength | 0.924 ± 0.035 (n=20) | 0.894 ± 0.032 (n=20) | 0.528 | 0.994 ± 0.042 (n=18) | 0.941 ± 0.036 (n=22) | 0.338 |
| Light/Dark Transition Test | Light Distance (cm) | 692 ± 45.2 (n=20) | 743 ± 56.3 (n=20) | 0.484 | 819 ± 58.7 (n=18) | 726 ± 48.7 (n=22) | 0.226 |
|  | Dark Distance (cm) | 1,360 ± 39.0 (n=20) | 1,434 ± 57.7 (n=20) | 0.290 | 1,510 ± 33.9 (n=18) | 1,458 ± 34.5 (n=22) | 0.297 |
|  | Light Stay Time (s) | 159 ± 12.1 (n=20) | 169 ± 13.9 (n=20) | 0.581 | 181 ± 12.9 (n=18) | 158 ± 11.4 (n=22) | 0.198 |
|  | Dark Stay Time (s) | 441 ± 12.1 (n=20) | 431 ± 13.9 (n=20) | 0.581 | 420 ± 12.9 (n=18) | 442 ± 11.4 (n=22) | 0.198 |
|  | Transitions | 30.3 ± 1.97 (n=20) | 32.6 ± 2.48 (n=20) | 0.481 | 34.0 ± 2.61 (n=18) | 31.7 ± 2.05 (n=22) | 0.483 |
|  | Latency (s) | 77.5 ± 13.3 (n=20) | 77.2 ± 16.3 (n=20) | 0.989 | 67.1 ± 8.61 (n=18) | 80.8 ± 11.6 (n=22) | 0.366 |
| Open Field Test | Total Distance (cm) | 9,473 ± 658 (n=20) | 10,438 ± 763 (n=20) | 0.344 | 14,350 ± 1,173 (n=18) | 10,245 ± 825 (n=22) | 0.006** |
|  | Vertical Activity (counts) | 855 ± 133 (n=20) | 837 ± 73.4 (n=20) | 0.906 | 1,243 ± 120 (n=18) | 568 ± 66.8 (n=22) | <0.001*** |
|  | Center Time (%) | 33.1 ± 3.46 (n=20) | 30.7 ± 2.92 (n=20) | 0.600 | 31.3 ± 3.28 (n=18) | 19.8 ± 3.39 (n=22) | 0.022* |
|  | Stereotypic Counts | 10,754 ± 591 (n=20) | 10,793 ± 595 (n=20) | 0.963 | 13,586 ± 854 (n=18) | 9,998 ± 618 (n=22) | 0.001** |
| Elevated Plus Maze | Total Distance (cm) | 2,063 ± 62.7 (n=20) | 1,917 ± 76.9 (n=20) | 0.151 | 2,122 ± 108 (n=18) | 1,690 ± 70.0 (n=22) | 0.001** |
|  | Open Arm Stay Time (%) | 11.3 ± 1.83 (n=20) | 10.6 ± 1.55 (n=20) | 0.792 | 8.47 ± 0.963 (n=18) | 4.90 ± 0.790 (n=22) | 0.006** |
|  | Total Entries | 47.7 ± 2.19 (n=20) | 43.1 ± 1.90 (n=20) | 0.126 | 47.2 ± 3.55 (n=18) | 37.0 ± 1.60 (n=22) | 0.008** |
|  | Open Arm Entries (%) | 27.3 ± 2.38 (n=20) | 29.8 ± 2.45 (n=20) | 0.479 | 24.8 ± 1.30 (n=18) | 21.8 ± 1.67 (n=22) | 0.181 |
| Hot Plate Test | Latency (s) | 7.30 ± 0.361 (n=20) | 6.76 ± 0.326 (n=20) | 0.278 | 6.62 ± 0.377 (n=18) | 7.11 ± 0.401 (n=22) | 0.388 |
| Rotarod Test | Trial 1 (s) | 122 ± 16.1 (n=20) | 119 ± 18.0 (n=20) | 0.879 | 70.4 ± 11.5 (n=18) | 57.3 ± 6.71 (n=22) | 0.313 |
|  | Trial 2 (s) | 138 ± 13.9 (n=20) | 143 ± 15.9 (n=20) | 0.818 | 132 ± 15.7 (n=18) | 94.6 ± 13.8 (n=22) | 0.083 |
|  | Trial 3 (s) | 155 ± 13.5 (n=20) | 147 ± 14.6 (n=20) | 0.721 | 146 ± 16.9 (n=18) | 111 ± 11.7 (n=22) | 0.083 |
|  | Trial 4 (s) | 209 ± 15.3 (n=20) | 172 ± 18.8 (n=20) | 0.138 | 183 ± 13.2 (n=18) | 144 ± 14.1 (n=22) | 0.052 |
|  | Trial 5 (s) | 187 ± 14.5 (n=20) | 197 ± 13.4 (n=20) | 0.615 | 201 ± 11.2 (n=18) | 157 ± 17.7 (n=22) | 0.055 |
|  | Trial 6 (s) | 183 ± 17.5 (n=20) | 195 ± 14.5 (n=20) | 0.590 | 189 ± 14.8 (n=18) | 164 ± 15.4 (n=22) | 0.257 |
|  | Trial 7 (s) | n/a | n/a | - | n/a | n/a | - |
|  | Trial 8 (s) | n/a | n/a | - | n/a | n/a | - |
|  | Trial 9 (s) | n/a | n/a | - | n/a | n/a | - |
| Crawley Social Interaction (Session 1) | Total Distance (cm) | 1,903 ± 86.2 (n=20) | 1,858 ± 117 (n=20) | 0.760 | 2,231 ± 105 (n=18) | 2,174 ± 74.2 (n=22) | 0.651 |
|  | Average Speed (cm/s) | 3.17 ± 0.144 (n=20) | 3.10 ± 0.195 (n=20) | 0.760 | 7.82 ± 0.206 (n=18) | 7.96 ± 0.152 (n=22) | 0.584 |
|  | Time near Stranger Cage (s) | 215 ± 20.3 (n=20) | 208 ± 17.8 (n=20) | 0.787 | 148 ± 12.5 (n=18) | 158 ± 16.0 (n=22) | 0.644 |
|  | Time near Empty Cage (s) | 68.2 ± 10.1 (n=20) | 81.5 ± 9.82 (n=20) | 0.349 | 93.7 ± 12.6 (n=18) | 104 ± 14.2 (n=22) | 0.595 |
|  | Entries into Stranger Cage | 12.1 ± 0.811 (n=20) | 11.0 ± 0.868 (n=20) | 0.360 | 11.7 ± 1.06 (n=18) | 10.7 ± 0.739 (n=22) | 0.459 |
|  | Entries into Empty Cage | 6.50 ± 0.545 (n=20) | 7.30 ± 0.915 (n=20) | 0.457 | 8.61 ± 0.829 (n=18) | 8.64 ± 0.619 (n=22) | 0.980 |
|  | Nose Contact Count with Stranger | 43.9 ± 3.70 (n=20) | 47.5 ± 4.25 (n=20) | 0.533 | 31.9 ± 2.36 (n=18) | 33.1 ± 2.78 (n=22) | 0.761 |
|  | Nose Contact Count with Empty | 15.1 ± 2.05 (n=20) | 18.9 ± 2.25 (n=20) | 0.226 | 21.7 ± 2.51 (n=18) | 24.2 ± 2.29 (n=22) | 0.464 |
|  | Time in Stranger Chamber (s) | 355 ± 21.5 (n=20) | 337 ± 19.5 (n=20) | 0.537 | 300 ± 20.5 (n=18) | 283 ± 21.8 (n=22) | 0.586 |
|  | Time in Center Chamber (s) | 61.7 ± 10.1 (n=20) | 76.8 ± 19.7 (n=20) | 0.498 | 85.0 ± 21.5 (n=18) | 71.4 ± 15.9 (n=22) | 0.607 |
|  | Time in Empty Chamber (s) | 183 ± 17.2 (n=20) | 186 ± 19.5 (n=20) | 0.909 | 216 ± 16.7 (n=18) | 246 ± 20.9 (n=22) | 0.279 |
|  | Entries into Stranger Chamber | 4.75 ± 0.403 (n=20) | 5.05 ± 0.467 (n=20) | 0.630 | 6.67 ± 0.518 (n=18) | 6.77 ± 0.518 (n=22) | 0.887 |
|  | Entries into Center Chamber | 9.40 ± 0.844 (n=20) | 9.25 ± 0.920 (n=20) | 0.905 | 12.2 ± 0.842 (n=18) | 12.4 ± 0.758 (n=22) | 0.870 |
|  | Entries into Empty Chamber | 5.10 ± 0.497 (n=20) | 4.80 ± 0.546 (n=20) | 0.687 | 6.17 ± 0.398 (n=18) | 6.32 ± 0.332 (n=22) | 0.770 |
|  | Nose Contact Duration with Stranger (s) | 133 ± 12.0 (n=20) | 128 ± 13.3 (n=20) | 0.783 | 95.9 ± 9.15 (n=18) | 87.1 ± 7.19 (n=22) | 0.451 |
|  | Nose Contact Duration with Empty (s) | 29.4 ± 4.60 (n=20) | 32.7 ± 3.99 (n=20) | 0.583 | 40.8 ± 5.63 (n=18) | 39.7 ± 3.75 (n=22) | 0.869 |
|  | Preference Ratio | 0.748 ± 0.033 (n=20) | 0.723 ± 0.037 (n=20) | 0.602 | 0.624 ± 0.037 (n=18) | 0.595 ± 0.042 (n=22) | 0.611 |
| Crawley Social Interaction (Session 2) | Total Distance (cm) | 1,853 ± 88.1 (n=20) | 1,808 ± 145 (n=20) | 0.795 | 2,030 ± 119 (n=18) | 1,993 ± 105 (n=22) | 0.814 |
|  | Average Speed (cm/s) | 3.09 ± 0.147 (n=20) | 3.01 ± 0.242 (n=20) | 0.796 | 7.53 ± 0.203 (n=18) | 7.71 ± 0.201 (n=22) | 0.532 |
|  | Time near Stranger Cage (s) | 182 ± 24.4 (n=20) | 158 ± 22.7 (n=20) | 0.480 | 108 ± 16.2 (n=18) | 114 ± 18.5 (n=22) | 0.825 |
|  | Time near Familiar Cage (s) | 93.1 ± 11.0 (n=20) | 104 ± 12.3 (n=20) | 0.511 | 97.9 ± 11.8 (n=18) | 118 ± 15.4 (n=22) | 0.318 |
|  | Entries into Stranger Cage | 10.6 ± 0.819 (n=20) | 9.20 ± 0.950 (n=20) | 0.271 | 9.06 ± 1.10 (n=18) | 8.41 ± 0.758 (n=22) | 0.623 |
|  | Entries into Familiar Cage | 7.50 ± 0.655 (n=20) | 8.00 ± 1.04 (n=20) | 0.687 | 8.33 ± 0.977 (n=18) | 10.3 ± 1.05 (n=22) | 0.193 |
|  | Nose Contact Count with Stranger | 37.4 ± 4.46 (n=20) | 33.7 ± 5.57 (n=20) | 0.607 | 24.7 ± 3.26 (n=18) | 24.4 ± 3.66 (n=22) | 0.951 |
|  | Nose Contact Count with Familiar | 21.7 ± 2.40 (n=20) | 27.0 ± 3.73 (n=20) | 0.240 | 23.8 ± 2.76 (n=18) | 27.7 ± 3.22 (n=22) | 0.376 |
|  | Time in Stranger Chamber (s) | 339 ± 23.8 (n=20) | 275 ± 28.1 (n=20) | 0.093 | 253 ± 22.9 (n=18) | 259 ± 30.4 (n=22) | 0.881 |
|  | Time in Center Chamber (s) | 51.0 ± 8.15 (n=20) | 82.6 ± 29.4 (n=20) | 0.307 | 104 ± 19.9 (n=18) | 47.8 ± 5.22 (n=22) | 0.005** |
|  | Time in Familiar Chamber (s) | 210 ± 22.4 (n=20) | 242 ± 30.0 (n=20) | 0.399 | 243 ± 28.2 (n=18) | 294 ± 28.5 (n=22) | 0.225 |
|  | Entries into Stranger Chamber | 4.85 ± 0.372 (n=20) | 4.70 ± 0.548 (n=20) | 0.822 | 5.94 ± 0.569 (n=18) | 5.59 ± 0.459 (n=22) | 0.627 |
|  | Entries into Center Chamber | 8.65 ± 0.796 (n=20) | 8.80 ± 1.10 (n=20) | 0.912 | 10.3 ± 1.05 (n=18) | 11.2 ± 0.942 (n=22) | 0.505 |
|  | Entries into Familiar Chamber | 4.40 ± 0.489 (n=20) | 4.60 ± 0.591 (n=20) | 0.796 | 5.06 ± 0.569 (n=18) | 6.23 ± 0.492 (n=22) | 0.126 |
|  | Nose Contact Duration with Stranger (s) | 78.4 ± 9.14 (n=20) | 85.0 ± 13.4 (n=20) | 0.687 | 56.5 ± 9.02 (n=18) | 54.8 ± 7.57 (n=22) | 0.887 |
|  | Nose Contact Duration with Familiar (s) | 46.6 ± 7.27 (n=20) | 52.2 ± 6.18 (n=20) | 0.563 | 48.9 ± 6.85 (n=18) | 51.9 ± 7.39 (n=22) | 0.777 |
|  | Preference Ratio | 0.625 ± 0.042 (n=20) | 0.566 ± 0.048 (n=19) | 0.360 | 0.524 ± 0.047 (n=18) | 0.475 ± 0.045 (n=22) | 0.450 |
| Prepulse Inhibition | Startle Amplitude at 110dB | 1.31 ± 0.138 (n=19) | 1.38 ± 0.172 (n=20) | 0.776 | 1.39 ± 0.140 (n=18) | 1.38 ± 0.130 (n=22) | 0.950 |
|  | Startle Amplitude at 120dB | 1.61 ± 0.103 (n=19) | 1.96 ± 0.210 (n=20) | 0.148 | 1.90 ± 0.151 (n=18) | 1.67 ± 0.158 (n=22) | 0.315 |
|  | Prepulse Inhibition 74-110dB (%) | 6.53 ± 5.63 (n=19) | 8.13 ± 5.00 (n=20) | 0.832 | 10.8 ± 5.72 (n=18) | 11.4 ± 3.49 (n=22) | 0.927 |
|  | Prepulse Inhibition 78-110dB (%) | 14.6 ± 4.91 (n=19) | 18.4 ± 5.15 (n=20) | 0.599 | 30.3 ± 3.90 (n=18) | 22.5 ± 3.64 (n=22) | 0.150 |
|  | Prepulse Inhibition 74-120dB (%) | 1.78 ± 5.24 (n=19) | 0.857 ± 3.28 (n=20) | 0.880 | 17.7 ± 3.13 (n=18) | 10.3 ± 4.35 (n=22) | 0.192 |
|  | Prepulse Inhibition 78-120dB (%) | 6.14 ± 4.84 (n=19) | 17.9 ± 3.27 (n=20) | 0.050 | 20.1 ± 2.72 (n=18) | 11.7 ± 4.19 (n=22) | 0.118 |
| Porsolt Forced Swim Test | Day 1 Distance (cm) | 1,189 ± 82.2 (n=19) | 1,047 ± 51.9 (n=20) | 0.151 | 1,459 ± 68.3 (n=18) | 1,314 ± 81.9 (n=22) | 0.195 |
|  | Day 1 Immobility (%) | 35.1 ± 3.69 (n=19) | 39.5 ± 3.06 (n=20) | 0.358 | 31.4 ± 3.00 (n=18) | 34.9 ± 3.11 (n=22) | 0.432 |
|  | Day 2 Distance (cm) | 840 ± 68.2 (n=19) | 886 ± 89.1 (n=20) | 0.685 | 854 ± 51.6 (n=18) | 898 ± 40.5 (n=22) | 0.502 |
|  | Day 2 Immobility (%) | 42.5 ± 4.03 (n=19) | 41.8 ± 3.98 (n=20) | 0.905 | 38.1 ± 3.38 (n=18) | 44.1 ± 3.06 (n=22) | 0.193 |
| Pattern Separation Test | Day 1 Distance, First 3 min (cm), Same | 555 ± 62.1 (n=10) | 601 ± 37.9 (n=10) | 0.537 | 765 ± 80.5 (n=9) | 778 ± 61.6 (n=11) | 0.903 |
|  | Day 1 Distance, First 3 min (cm), Different | 584 ± 25.2 (n=10) | 575 ± 50.2 (n=10) | 0.869 | 761 ± 46.8 (n=9) | 770 ± 41.5 (n=11) | 0.890 |
|  | Day 2 Distance, First 3 min (cm), Same | 390 ± 45.6 (n=10) | 477 ± 34.3 (n=10) | 0.143 | 507 ± 72.1 (n=9) | 449 ± 55.1 (n=11) | 0.524 |
|  | Day 2 Distance, First 3 min (cm), Different | 629 ± 46.8 (n=10) | 572 ± 49.1 (n=10) | 0.408 | 665 ± 60.0 (n=9) | 579 ± 54.6 (n=11) | 0.305 |
|  | Day2/Day1 Distance Ratio (%), Same | 76.1 ± 8.87 (n=10) | 79.6 ± 3.28 (n=10) | 0.716 | 67.0 ± 7.16 (n=9) | 56.8 ± 4.25 (n=11) | 0.220 |
|  | Day2/Day1 Distance Ratio (%), Different | 108 ± 7.20 (n=10) | 103 ± 9.41 (n=10) | 0.701 | 86.4 ± 4.22 (n=9) | 75.9 ± 6.70 (n=11) | 0.227 |
| Object Location Test | Stay Time near Object in Familiar Location (s) | 144 ± 15.1 (n=19) | 182 ± 21.9 (n=20) | 0.168 | 203 ± 18.2 (n=18) | 134 ± 14.1 (n=22) | 0.004** |
|  | Stay Time near Object in Novel Location (s) | 196 ± 16.5 (n=19) | 147 ± 16.2 (n=20) | 0.041* | 159 ± 17.5 (n=18) | 236 ± 26.7 (n=22) | 0.027* |
|  | Stay Time Ratio (Novel / (Familiar+Novel)) | 0.582 ± 0.026 (n=19) | 0.465 ± 0.038 (n=20) | 0.017* | 0.441 ± 0.033 (n=18) | 0.629 ± 0.035 (n=22) | <0.001*** |
| Fear Conditioning | Conditioning Distance (cm) | 1,104 ± 51.0 (n=18) | 1,060 ± 52.9 (n=20) | 0.559 | 1,254 ± 58.8 (n=18) | 1,042 ± 40.8 (n=22) | 0.004** |
|  | Conditioning Freezing (%) | 35.6 ± 2.44 (n=18) | 37.1 ± 2.69 (n=20) | 0.686 | 31.6 ± 2.47 (n=18) | 37.5 ± 2.06 (n=22) | 0.073 |
|  | Day 2 Context Distance (cm) | 295 ± 31.2 (n=18) | 293 ± 24.0 (n=20) | 0.968 | 343 ± 34.5 (n=18) | 305 ± 25.8 (n=22) | 0.370 |
|  | Day 2 Context Freezing (%) | 57.7 ± 3.71 (n=18) | 58.6 ± 3.07 (n=20) | 0.847 | 53.6 ± 4.46 (n=18) | 59.5 ± 2.91 (n=22) | 0.255 |
|  | Day 2 Cued Test, Pre-cue Distance (cm) | 313 ± 21.6 (n=18) | 310 ± 23.6 (n=20) | 0.927 | 355 ± 26.4 (n=18) | 315 ± 20.7 (n=22) | 0.231 |
|  | Day 2 Cued Test, Pre-cue Freezing (%) | 39.8 ± 4.01 (n=18) | 39.6 ± 3.91 (n=20) | 0.976 | 36.5 ± 3.60 (n=18) | 40.7 ± 2.69 (n=22) | 0.344 |
|  | Day 2 Cued Test, Cue Distance (cm) | 90.4 ± 14.8 (n=18) | 102 ± 12.1 (n=20) | 0.555 | 88.8 ± 12.8 (n=18) | 58.4 ± 6.23 (n=22) | 0.029* |
|  | Day 2 Cued Test, Cue Freezing (%) | 77.2 ± 3.25 (n=18) | 78.1 ± 2.64 (n=20) | 0.836 | 77.5 ± 3.23 (n=18) | 82.9 ± 1.68 (n=22) | 0.132 |
|  | Day 30 Context Distance (cm) | 248 ± 29.1 (n=18) | 292 ± 33.6 (n=20) | 0.335 | 396 ± 54.8 (n=18) | 265 ± 35.6 (n=22) | 0.046* |
|  | Day 30 Context Freezing (%) | 69.8 ± 2.85 (n=18) | 67.1 ± 3.59 (n=20) | 0.561 | 58.7 ± 4.09 (n=18) | 66.8 ± 3.24 (n=22) | 0.124 |
|  | Day 30 Cued Test, Pre-cue Distance (cm) | 171 ± 13.9 (n=18) | 209 ± 19.6 (n=20) | 0.131 | 288 ± 35.9 (n=18) | 234 ± 19.0 (n=22) | 0.176 |
|  | Day 30 Cued Test, Pre-cue Freezing (%) | 61.0 ± 3.32 (n=18) | 58.9 ± 3.68 (n=20) | 0.669 | 48.1 ± 4.79 (n=18) | 53.5 ± 3.09 (n=22) | 0.333 |
|  | Day 30 Cued Test, Cue Distance (cm) | 55.1 ± 10.7 (n=18) | 63.8 ± 10.1 (n=20) | 0.560 | 75.9 ± 16.0 (n=18) | 46.6 ± 5.88 (n=22) | 0.072 |
|  | Day 30 Cued Test, Cue Freezing (%) | 88.2 ± 2.65 (n=18) | 86.4 ± 3.10 (n=20) | 0.666 | 81.5 ± 2.89 (n=18) | 88.3 ± 1.53 (n=22) | 0.034* |
| Nest Building Test | Score | 3.50 ± 0.294 (n=18) | 3.75 ± 0.204 (n=20) | 0.482 | 4.06 ± 0.206 (n=18) | 3.77 ± 0.146 (n=22) | 0.258 |
| Sucrose Preference Test | 0.5% Sucrose Intake (ml) | 11.1 ± 0.495 (n=18) | 10.3 ± 0.350 (n=20) | 0.180 | 11.2 ± 0.662 (n=18) | 12.3 ± 0.463 (n=22) | 0.163 |
|  | 0.5% Water Intake (ml) | 5.99 ± 0.302 (n=18) | 5.88 ± 0.264 (n=20) | 0.795 | 6.28 ± 0.448 (n=18) | 5.63 ± 0.307 (n=22) | 0.226 |
|  | 0.5% Total Intake (ml) | 17.1 ± 0.552 (n=18) | 16.2 ± 0.497 (n=20) | 0.222 | 17.5 ± 0.309 (n=18) | 17.9 ± 0.585 (n=22) | 0.510 |
|  | 0.5% Preference (%) | 64.7 ± 1.96 (n=18) | 63.7 ± 1.07 (n=20) | 0.675 | 63.4 ± 3.19 (n=18) | 68.6 ± 1.20 (n=22) | 0.104 |
|  | 1.0% Sucrose Intake (ml) | 13.2 ± 0.754 (n=18) | 12.4 ± 0.470 (n=20) | 0.359 | 15.0 ± 0.607 (n=18) | 16.1 ± 0.653 (n=22) | 0.246 |
|  | 1.0% Water Intake (ml) | 4.29 ± 0.390 (n=18) | 4.73 ± 0.444 (n=20) | 0.463 | 3.38 ± 0.370 (n=18) | 2.84 ± 0.128 (n=22) | 0.141 |
|  | 1.0% Total Intake (ml) | 17.5 ± 0.822 (n=18) | 17.1 ± 0.458 (n=20) | 0.693 | 18.4 ± 0.318 (n=18) | 18.9 ± 0.597 (n=22) | 0.471 |
|  | 1.0% Preference (%) | 74.3 ± 3.05 (n=18) | 72.6 ± 2.24 (n=20) | 0.651 | 81.2 ± 2.33 (n=18) | 84.6 ± 0.892 (n=22) | 0.147 |
|  | 2.0% Sucrose Intake (ml) | 17.1 ± 0.928 (n=18) | 17.2 ± 0.444 (n=20) | 0.896 | 21.0 ± 0.903 (n=18) | 23.8 ± 1.22 (n=22) | 0.093 |
|  | 2.0% Water Intake (ml) | 2.76 ± 0.718 (n=18) | 2.35 ± 0.169 (n=20) | 0.562 | 1.79 ± 0.182 (n=18) | 1.52 ± 0.095 (n=22) | 0.174 |
|  | 2.0% Total Intake (ml) | 19.9 ± 0.550 (n=18) | 19.6 ± 0.454 (n=20) | 0.695 | 22.8 ± 0.841 (n=18) | 25.3 ± 1.21 (n=22) | 0.121 |
|  | 2.0% Preference (%) | 85.9 ± 3.67 (n=18) | 88.0 ± 0.835 (n=20) | 0.563 | 91.8 ± 0.921 (n=18) | 93.7 ± 0.461 (n=22) | 0.062 |
| Social Interaction Test | Total Duration of Contact (s) | 41.2 ± 3.23 (n=10) | 52.4 ± 11.2 (n=10) | 0.349 | 39.7 ± 3.81 (n=9) | 59.8 ± 3.59 (n=11) | 0.001** |
|  | Total Duration of Active Contact (s) | 12.8 ± 1.28 (n=10) | 12.1 ± 0.890 (n=10) | 0.659 | 13.0 ± 1.20 (n=9) | 14.1 ± 0.946 (n=11) | 0.475 |
|  | Mean Duration per Contact (s) | 0.940 ± 0.060 (n=10) | 1.17 ± 0.196 (n=10) | 0.276 | 0.933 ± 0.058 (n=9) | 1.34 ± 0.111 (n=11) | 0.008** |
|  | Number of Contacts | 43.6 ± 3.47 (n=10) | 43.2 ± 2.37 (n=10) | 0.925 | 41.7 ± 2.88 (n=9) | 46.4 ± 2.38 (n=11) | 0.221 |
|  | Distance Traveled | 3,285 ± 79.7 (n=10) | 3,263 ± 200 (n=10) | 0.918 | 3,616 ± 113 (n=9) | 3,215 ± 168 (n=11) | 0.076 |
| Home Cage Social Interaction | Mean Number of Particles, 24 h | 1.36 ± 0.037 (n=8) | 1.28 ± 0.014 (n=10) | 0.037* | 1.24 ± 0.018 (n=9) | 1.23 ± 0.011 (n=10) | 0.489 |
|  | Mean Number of Particles, Light Phase | 1.29 ± 0.055 (n=8) | 1.18 ± 0.020 (n=10) | 0.071 | 1.15 ± 0.024 (n=9) | 1.15 ± 0.012 (n=10) | 0.813 |
|  | Mean Number of Particles, Dark Phase | 1.43 ± 0.036 (n=8) | 1.37 ± 0.013 (n=10) | 0.096 | 1.33 ± 0.018 (n=9) | 1.31 ± 0.013 (n=10) | 0.302 |
|  | Activity Level, 24 h | 137,605 ± 4,392 (n=8) | 157,131 ± 15,898 (n=10) | 0.302 | 142,602 ± 13,123 (n=9) | 120,181 ± 5,925 (n=10) | 0.125 |
|  | Activity Level, Light Phase | 74,810 ± 2,903 (n=8) | 88,058 ± 11,493 (n=10) | 0.330 | 74,531 ± 6,376 (n=9) | 68,532 ± 5,026 (n=10) | 0.466 |
|  | Activity Level, Dark Phase | 200,401 ± 7,650 (n=8) | 226,203 ± 21,008 (n=10) | 0.310 | 210,674 ± 20,398 (n=9) | 171,831 ± 9,112 (n=10) | 0.089 |
| ***Follow-up tests*** | | | | | | | |
| Open Field Test | Total Distance (cm) | 3,384 ± 175 (n=13) | 4,306 ± 185 (n=18) | 0.002** | 3,338 ± 194 (n=10) | 3,880 ± 158 (n=9) | 0.047* |
|  | Center Time (%) | 24.4 ± 3.18 (n=13) | 11.9 ± 1.81 (n=18) | 0.001** | 13.1 ± 3.50 (n=10) | 10.3 ± 2.05 (n=9) | 0.506 |
| Elevated Plus Maze | Total Distance (cm) | 940 ± 77.2 (n=13) | 1,180 ± 50.5 (n=18) | 0.011* | 1,035 ± 88.9 (n=10) | 1,059 ± 83.1 (n=9) | 0.846 |
|  | Open Arm Stay Time (%) | 24.5 ± 6.51 (n=13) | 22.8 ± 3.77 (n=18) | 0.810 | 14.3 ± 3.36 (n=10) | 10.7 ± 2.87 (n=9) | 0.436 |
|  | Open Arm Entries | 11.5 ± 1.77 (n=13) | 16.6 ± 2.04 (n=18) | 0.080 | 11.0 ± 1.59 (n=10) | 10.0 ± 2.02 (n=9) | 0.699 |
| Novelty-Suppressed Feeding Test | Latency to Feed (s) | 221 ± 34.5 (n=12) | 296 ± 53.6 (n=7) | 0.236 | 307 ± 45.0 (n=10) | 319 ± 50.5 (n=9) | 0.853 |
|  | Home-Cage Food Consumption (g) | 0.492 ± 0.057 (n=12) | 0.486 ± 0.051 (n=7) | 0.945 | 0.490 ± 0.038 (n=10) | 0.411 ± 0.068 (n=9) | 0.310 |

**Table S4. Summary of behavioral test results in Alox12 KO and Alox12/15 KO mice.** Results from the comprehensive behavioral test battery and follow-up tests conducted in separate cohorts are shown for male and female mice. Data are mean ± SEM, with sample sizes in parentheses. *P < 0.05, **P < 0.01, ***P < 0.001 for unpaired t tests; n/a, not applicable; -, not available. For the home cage social interaction test, values were averaged over 3 days for each pair of mice, separately for the full 24-h period, the light phase (07:00-19:00), and the dark phase (19:00-07:00). For this test, n denotes the number of mouse pairs. For the Crawley social interaction test (Session 2), the preference ratio could not be calculated for one female Alox12 KO mouse that spent no time near either cage (n = 19 for this measure). For the pattern separation test, Same and Different indicate testing on day 2 in the same context as or a different context from that on day 1, respectively.

| Primer name | Purpose | Sequence (5’-3’) |
| --- | --- | --- |
| *Alox12* N6a | Genotyping | ATA GCA GCG GAC TGT AAG GA |
| *Alox12* N6b | Genotyping | TAA ACA CGT TTG AGG CCC AT |
| *Alox12* Ins3 | Genotyping | GTC ATG GCG TTT AAA CCT TAA T |
| *Alox12/15* rev WT | Genotyping | CCA TAG ACG AGA CCA GCA CA |
| *Alox12/15* rev KO | Genotyping | GGG AGG ATT GGG AAG ACA AT |
| *Alox12/15* common | Genotyping | GGC TGC CTG AAG AGG TAC AG |
| *Alox12* forward | RT-qPCR | GCC ACC TGG AAA GAA GGC TT |
| *Alox12* reverse | RT-qPCR | TGA GGC CCA TTT CCA GAA CC |
| *Alox12/15* forward | RT-qPCR | CTG TTA CCG ATG GGT TCA GG |
| *Alox12/15* reverse | RT-qPCR | AGT TCC TCC TCC CTG TGG TT |
| *Actb* forward | RT-qPCR | CAT TGC TGA CAG GAT GCA GAA GG |
| *Actb* reverse | RT-qPCR | TGC TGG AAG GTG GAC AGT GAG G |

**Table S5. Primers used for genotyping and RT-qPCR.** *Alox12* N6a, *Alox12* N6b, and *Alox12* Ins3 were used for genotyping Alox12 KO mice, whereas *Alox12/15* rev WT, *Alox12/15* rev KO, and *Alox12/15* common were used for genotyping Alox12/15 KO mice. The forward and reverse primers for Alox12, Alox12/15, and Actb were used for RT-qPCR, with Actb serving as the reference gene.
