## Supplementary Materials and Methods for "Roles of 12-lipoxygenase-associated lipid mediators in mood disorders and peripheral immune regulation of emotional behavior"

**Generation of knockout mouse lines**

Alox12 knockout (KO) mice were generated on a C57BL/6N background by CRISPR/Cas9-mediated insertion of a stop-codon cassette into exon 4 of Alox12. Zygotes were obtained by in vitro fertilization and electroporated as described previously (*1*), using a guide RNA (gRNA) targeting Alox12 exon 4 (5’-GGA CTT TGA ATG GAC GTT GA-3’) and a single-stranded oligodeoxynucleotide (ssODN) donor containing the stop-codon cassette (5’-TCC AAA TAT GAG ATT CCA TGA GGA GAA GAG ACT GGA CTT TGA ATG GAC GTG TCA TGG CGT TTA AAC CTT AAT TAA GCT GTT GTA GTG AAG GCG GGG TAA GGA GAG GGT GGA CGC TCA TGG GAT GGG GTC TGG GAG-3’). The resulting two-cell embryos were transferred into pseudopregnant ICR females. Founder mice were identified by PCR genotyping, and the edited locus was confirmed by Sanger sequencing. A confirmed founder was crossed with wild-type (WT) C57BL/6N mice, and the resulting line was backcrossed to C57BL/6N for more than 2 generations. Routine genotyping was performed by PCR using primers (forward: 5’-ATA GCA GCG GAC TGT AAG GA-3’; reverse: 5’-TAA ACA CGT TTG AGG CCC AT-3’), yielding 231-bp and 266-bp products from the WT and KO alleles, respectively. When needed, the presence of the KO allele was further confirmed using the same reverse primer and an alternative forward primer (5’-GTC ATG GCG TTT AAA CCT TAA T-3’). Homozygous Alox12 KO mice and WT littermates derived from heterozygous intercrosses were used for experiments.

**Single-cell RNA-seq data processing and analysis**

Erythrocytes were lysed with ACK lysing buffer (Thermo Fisher Scientific) until the cell pellet appeared white. The remaining cells were washed with phosphate-buffered saline (PBS) (pH 7.4) containing 0.04% bovine serum albumin (BSA), resuspended in 100 μL of PBS containing 1% BSA, and passed through a 40-μm cell strainer. Cell concentrations were adjusted before library preparation.

Gene expression reads were aligned to the mouse reference genome (GRCm39) using Cell Ranger (v9.0.1) to generate gene-by-cell matrices of unique molecular identifier (UMI) counts. These UMI count matrices were corrected for ambient RNA contamination using SoupX (v1.6.2). Cells with 1,000-4,000 detected genes and <10% mitochondrial reads were retained. Data were normalized in Seurat (v5.4.0) and subjected to PCA, with principal components selected using the JackStraw procedure. Harmony (v1.2.4) was applied to the PCA embeddings to correct for sample-to-sample variation, and the resulting embeddings were used for initial clustering with the Louvain algorithm. After removing doublets using scDblFinder (v1.24.10) and excluding erythroid and unclassifiable cells, PCA and Harmony were repeated. The resulting Harmony-corrected embeddings were used for Louvain clustering and UMAP visualization.

Six major immune cell populations were identified using canonical marker genes. Each population was re-clustered after recomputing PCA and Harmony, and subtypes were annotated using subset-specific marker genes. Clusters showing platelet, erythrocyte, or other lineage contamination were excluded. Group 1 innate lymphoid cells (ILC1s; Cd3e-low, Ncr1⁺, Itga1⁺, Eomes⁻) were grouped with NK cells at the major population level because of shared NK-associated markers. Differences in cell-type and subtype proportions between genotypes were assessed using propeller (speckle v1.10.0) with logit-transformed proportions and robust empirical Bayes moderation, treating each mouse as a biological replicate.

For Fig. 4T, NKT cells with at least one SoupX-corrected UMI for Il4 or Ifng were classified as Il4- or Ifng-expressing cells, respectively. Their numbers were expressed as percentages of all analyzed cells from each mouse.

**Pseudobulk differential gene expression analysis**

SoupX-corrected UMI counts were summed for each cell subtype within each mouse, yielding one pseudobulk sample per mouse per subtype (n = 3 per genotype). Genes with total counts <10 across the six pseudobulk samples were excluded. To minimize ambient RNA-derived signals, erythrocyte genes (Hba-a1, Hba-a2, Hbb-bs, Hbb-bt, Hbb-bh1, and Alas2), platelet-associated genes (Pf4, Ppbp, Gp9, Itga2b, Tubb1, Gp1bb, Slc6a4, Gp5, Treml1, and Vwf), and, in non-B cell subtypes, immunoglobulin heavy-, kappa-, and lambda-chain genes were excluded. Immunoglobulin and T cell receptor V-segment genes (Igkv, Ighv, Iglv, Trav, Trbv, Trdv, and Trgv) were excluded from all subtypes because of clonally restricted V(D)J usage.

Differential expression was tested using DESeq2 (v1.50.2), with log2 fold-change estimates stabilized using the normal shrinkage estimator. Because Alox15 is disrupted by insertion of a neomycin resistance cassette in Alox12/15 KO mice (*2*), reads mapping to Alox15 in KO cells could originate from the targeted allele and were not interpreted as evidence of functional Alox15 expression. Moreover, because this KO line was generated using 129-derived embryonic stem cells, differential expression of genes near the targeted locus could reflect residual 129-derived flanking sequences rather than Alox15 deficiency. Accordingly, Alox15 and genes within 1 Mb of this locus on chromosome 11 were excluded from differential expression results.

**Single-cell BCR repertoire analysis**

scBCR-seq data were processed using Cell Ranger (v9.0.1) with the 10x Genomics mouse V(D)J reference (vdj_GRCm38_alts_ensembl-7.0.0) and linked to B cells in the scRNA-seq dataset by cell barcode. Only productive contigs from cells identified by Cell Ranger were analyzed. Cells with more than one distinct CDR3 sequence among productive immunoglobulin heavy-chain (IGH) contigs were excluded. When multiple productive IGH contigs with identical CDR3 sequences were present in a cell, the contig with the highest UMI count was selected.

Immunoglobulin isotypes (IgM, IgD, IgG1, IgG2b, IgG2c, IgG3, IgA, or IgE) were assigned based on the IGH constant-region gene and categorized as unswitched (IgM or IgD) or class-switched (IgG, IgA, or IgE). Clonotypes were defined by Cell Ranger separately for each mouse. B cells belonging to clonotypes comprising two or more cells within the same mouse were classified as clonally expanded. Repertoire diversity was assessed using Shannon entropy and the inverse Simpson index. To account for differences in cell numbers among mice, BCR⁺ B cells were randomly downsampled to 1,117 cells per mouse, corresponding to the minimum number of BCR⁺ B cells among the six mice. Both diversity indices were calculated for each mouse and averaged over 100 iterations.

**Cell-cell communication analysis**

Cell-cell communication was inferred separately for WT and Alox12/15 KO cells using CellChat (v2.2.0.9001) (*3*), based on the six major immune cell populations and the CellChatDB.mouse ligand-receptor database. Overexpressed genes and ligand-receptor interactions were identified for each genotype. Communication probabilities were calculated using the triMean method without weighting by cell population size. Interactions involving cell groups with fewer than 10 cells were removed, and only interactions significant by permutation testing (P < 0.05; 100 permutations) were retained.

Pathway-level communication probabilities were obtained by summing those of significant ligand-receptor pairs within each pathway. Aggregated interaction networks were generated using aggregateNet. To compare overall communication strengths between genotypes, log2 fold changes (KO/WT) were calculated from the aggregated networks after adding a pseudocount of 1 × 10⁻⁶ to the communication strengths of both genotypes and visualized as a heatmap and a directed circular network diagram. For NKT-to-B cell communication, relative information flow was calculated using rankNet as the percentage contribution of each genotype to the combined pathway-level communication probability of both genotypes.

**Comprehensive behavioral test battery**

Male and female Alox12 KO and Alox12/15 KO mice and their respective WT littermates were subjected to a comprehensive battery of 16 behavioral tests, based on previously described protocols with modifications (*4-6*). The battery was carried out in six batches. The tests began at 10-11 weeks of age and were performed in the following fixed order (Table S3): general health and neurological screen, light/dark transition test, open field test, elevated plus maze test, hot plate test, social interaction test in a novel environment, rotarod test, three-chamber sociability and social novelty preference test, acoustic startle response and prepulse inhibition test, Porsolt forced swim test, nest building test, sucrose preference test, pattern separation test, object location test, contextual and cued fear conditioning test, and home cage social interaction monitoring. Within each batch, all genotypes underwent the same test on the same day, with the order of removal from home cages and test chamber assignments counterbalanced across genotypes. To minimize olfactory cues, apparatuses were cleaned with 70% ethanol or super-hypochlorous water after each test. Behavioral data were acquired and analyzed automatically using programs developed on NIH Image or ImageJ (ImageLD, ImageEP, ImageSI, ImageCSI, ImagePS, ImageOF, ImageFZ, and ImageHA). These programs were adapted for the individual tests (*4, 5*) and are freely available from the Mouse Phenotype Database (http://www.mouse-phenotype.org/software.html) (*7*). The procedures for each test are described below.

General health and neurological screen: The righting, whisker-twitch, and ear-twitch reflexes were evaluated, and physical features including the presence of whiskers and of bald hair patches were recorded. Body weight and rectal temperature were measured. Neuromuscular strength was assessed with the grip strength and wire hang tests. Forelimb grip strength was measured with a grip strength meter (O’Hara & Co., Tokyo, Japan): mice were held by the tail while their forepaws grasped a wire grid and were gently pulled backward until they released their grip, and the peak force applied by the forelimbs was recorded in Newtons. Each mouse was tested three times, and the largest value was used for analysis.

Light/dark transition test: A cage (42 × 21 ×25 cm; O’Hara & Co.) was divided equally into light (360-420 lux) and dark (0.1-0.3 lux) compartments connected by a doorway. Mice were placed in the dark compartment and allowed to explore freely for 10 min. Distance traveled, number of transitions, latency to first entry into the light compartment, and time spent therein were measured using ImageLD or TimeLD4 (O’Hara & Co.). Two WT and two Alox12/15 KO males from the first batch were excluded from this analysis because of technical problems with video recording.

Open field test: Mice were placed in a corner of an apparatus (40 × 40 × 30 cm; AccuScan Instruments) with the floor center illuminated at 100 lux and monitored for 120 min. Total distance traveled, vertical activity (rearing, measured by photobeam interruptions), time spent in the center (20 × 20 cm), and photobeam interruptions reflecting stereotypic behavior were recorded.

Elevated plus maze test: The elevated plus maze (O’Hara & Co.) comprised two open arms (25 × 5 cm), two closed arms of the same size with 15-cm-high transparent walls, and a central square (5 × 5 cm). The arms and central square were made of white plastic and elevated 55 cm above the floor. Arms of the same type were positioned opposite each other, and open arms had raised ledges (3 mm thick and high) to prevent falls. Mice were placed in the center facing a closed arm, and arm entries, distance traveled, percentage of open-arm entries, and percentage of time spent in open arms were measured for 10 min using ImageEP.

Hot plate test: Sensitivity to a painful stimulus was assessed by placing mice on a hot plate at 55.0 (± 0.3) °C (Columbus Instruments, Columbus, OH, USA) and recording the latency to the first hind-paw response, defined as a foot shake or a paw lick.

Social interaction test in a novel environment: Two mice of the same genotype and sex, matched for body weight (< 15% difference) and previously housed in different cages, were placed together in an acrylic box (40 × 40 × 30 cm) and allowed to explore freely for 10 min. The total number of contacts, total duration of contacts, total duration of active contacts, mean duration per contact, and total distance traveled were recorded and analyzed automatically using the ImageSI program. An active contact was defined as a contact during which one or both mice moved at a velocity of at least 10 cm/s.

Rotarod test: Motor coordination and balance were assessed with an accelerating rotarod (UGO Basile, Varese, Italy). Mice were placed on a rotating drum (3 cm in diameter), and the latency to fall was measured; the rotation speed increased from 4 to 40 rpm over a 5-min period. Each mouse underwent three consecutive trials per day for two or three consecutive days.

Crawley’s sociability and social novelty preference test: The apparatus (O’Hara & Co.) consisted of three chambers (20 × 40 × 47 cm for each) arranged side by side and separated by clear Plexiglas walls. Adjacent chambers were connected by openings (5 × 3 cm), allowing mice to move freely among the three chambers. A wire cage of a quarter-cylindrical shape (10.5 cm in radius, 21.3 cm in height, with vertical bars 0.5 cm apart) was placed in a corner of each outer chamber. A video camera was mounted above the apparatus to record mouse behavior. During the habituation session, a subject mouse was placed in the central chamber and allowed to explore freely for 10 min, with the wire cages in both outer chambers left empty. During the sociability session, an unfamiliar mouse (stranger 1) that had no prior contact with the subject was placed in one of the wire cages, the side being alternated between trials, and the subject mouse was placed in the central chamber and allowed to explore freely for 10 min. During the social novelty preference session, a second unfamiliar mouse (stranger 2) was placed in the previously empty wire cage, and the subject mouse was placed in the central chamber and allowed to explore freely for 10 min, so that it could choose between the now-familiar stranger 1 and the novel stranger 2. Stranger mice were C57BL/6J mice of the same sex as the subject mice (Japan SLC, Shizuoka, Japan) and used at 8-11 weeks of age. The time spent in each chamber and the time spent around each cage were calculated automatically from video images using the ImageCSI program.

Startle response and prepulse inhibition test: The test was performed using a startle reflex measurement system (O’Hara & Co.). Each mouse was placed in a Plexiglas cylinder mounted on an acceleration sensor in a sound-attenuating chamber and allowed to acclimate for 10 min before testing. Startle stimuli consisted of 40-ms bursts of white noise at 110 or 120 dB, presented against a background noise level of 70 dB. The first two trials consisted of startle stimuli alone (110 or 120 dB). In the subsequent four trials, a 100-ms prepulse at 74 or 78 dB was presented immediately before the startle stimulus, yielding four prepulse-startle combinations (74-110, 78-110, 74-120, and 78-120 dB). Startle responses were sampled at 1-ms intervals over a 140-ms recording period extending from the onset of the prepulse to the end of the startle stimulus. The peak response amplitude during the recording period was used as the measure of startle magnitude. The mean intertrial interval was 15 s (range, 10-20 s).

Porsolt forced swim test: Mice were placed in a Plexiglas cylinder (20 cm high, 10 cm in diameter; O’Hara & Co.) filled with water at approximately 23°C. The water depth was 7.5 cm for the first two batches and was increased to 12 cm for the remaining batches to prevent mice from touching the bottom of the cylinder. Mice were tested for 10 min on each of two consecutive days. The percentage of time spent immobile was automatically quantified using the ImagePS program.

Nest building test: Mice were housed individually in cages containing paper chip bedding and a square pad of compressed cotton fibers (Nestlet; Ancare, Bellmore, NY, USA), with no additional nesting material. The following morning, the extent of Nestlet shredding and the structure of the resulting nest were assessed on a five-point scale, as previously described (*8*): (1) the Nestlet was largely untouched, with more than 90% remaining intact; (2) the Nestlet was partially torn, with 50-90% remaining intact; (3) the Nestlet was mostly shredded, with less than 50% remaining intact, but no identifiable nest site was present, and less than 90% of the shredded material was concentrated within one quarter of the cage floor area; (4) more than 90% of the Nestlet was shredded and gathered within one quarter of the cage floor area to form an identifiable but flat nest, with walls exceeding the body height of a mouse curled up on its side along less than 50% of the nest circumference; and (5) more than 90% of the Nestlet was shredded and arranged into a crater-shaped nest, with walls exceeding the body height of a mouse curled up on its side along more than 50% of the nest circumference.

Sucrose preference test: Mice were housed individually and habituated to drinking from water bottles for 3 days before testing. Mice were then given access to two bottles, one containing water and the other containing sucrose solution, with sucrose concentrations tested in ascending order (0.5%, 1%, and 2%). The positions of the water and sucrose bottles were counterbalanced across mice. Both bottles were weighed daily, with each sucrose concentration tested for 24 h on three consecutive days. Sucrose preference was calculated as the decrease in weight of the sucrose bottle divided by the combined decrease in weight of both bottles, expressed as a percentage.

Pattern separation test: The test was performed to assess the ability of mice to discriminate between two contexts. Two chambers were used: chamber A, a transparent acrylic chamber (30 × 30 × 30 cm) with an 8-mm wire mesh floor, and chamber B, a white opaque cylindrical chamber (34 cm in diameter, 30 cm high). Each chamber was placed inside a sound-attenuating box, with the center of the floor illuminated at 100 lux. Mice were transferred to the sound-attenuated testing room at least 30 min before each session for acclimation. On day 1, all mice were placed in chamber A and allowed to explore freely for 6 min. Mice were then assigned to two groups, balanced for the mean distance traveled on day 1 and cage of origin. On day 2, mice were allowed to explore either the familiar context (chamber A) or the novel context (chamber B) for 3 min, depending on group assignment. Images were acquired at one frame per second and analyzed automatically using the ImageOF program.

Object location test: Each mouse was placed in a corner of an open field apparatus (40 × 40 × 30 cm; O’Hara & Co., Tokyo, Japan) with the center of the floor illuminated at 100 lux. On days 1-3, mice were allowed to explore the apparatus freely for 10 min per day for habituation. On day 4 (training session), two identical objects were placed in the central area, 20 cm apart, and mice were allowed to explore for 15 min. On day 5 (test session), one object remained in its original position, whereas the other was moved to a novel location within the apparatus. Mice were allowed to explore for 15 min, and the time spent exploring the relocated object and the total time spent exploring both objects were measured. Preference for the relocated object was calculated as the time spent exploring the relocated object divided by the total time spent exploring both objects, expressed as a percentage.

Contextual and cued fear conditioning tests: Mice were placed in a conditioning chamber (26 × 34 × 29 cm) in a sound-attenuated room and allowed to explore freely for 2 min. An auditory cue (55-dB white noise) was presented for 30 s as the conditioned stimulus (CS), and a foot shock (0.3 mA) was delivered during the final 2 s of the CS as the unconditioned stimulus (US). Three CS-US pairings were presented at 120-s intervals. At 1 and 30 days after conditioning, contextual fear was assessed by returning mice to the conditioning chamber and video-recording their behavior for 5 min. More than 30 min after each contextual test, cued fear was assessed in a different context using a triangular box (35 × 35 × 40 cm) made of opaque white plastic and located in a different sound-attenuated room. Mice were allowed to explore freely for an initial 3 min without the CS, followed by 3 min with the CS. Behavior was video-recorded throughout the test. Freezing behavior was automatically quantified in 1-min bins using the ImageFZ program.

Home cage social interaction monitoring: The apparatus consisted of a home cage (25 × 15 × 12.5 cm) with an 11-cm-high filtered plastic lid, on top of which a downward-facing infrared video camera was mounted.

Two mice of the same genotype and sex that had previously been housed separately were placed together in the home cage, and their social interactions and locomotor activity were monitored for 1 week. Images were acquired at one frame per second. Social contact was assessed by counting the number of particles corresponding to mouse bodies in each image: two particles indicated that the mice were apart, whereas a single particle indicated that they were in contact. Locomotor activity was quantified by counting the pixels that changed between successive frames. Image acquisition and analysis were performed automatically using the ImageHA program.

**Additional behavioral tests**

Anxiety-related and passive coping behaviors were further assessed in cohorts separate from those used for the comprehensive behavioral test battery, using the open field, elevated plus maze, novelty-suppressed feeding, and forced swim tests.

The open field test was performed as previously described (*9*). Mice were allowed to explore a 50 × 50 cm chamber freely for 10 min under 10-lux illumination. Behavior was video-recorded and analyzed using SMART tracking software (Panlab Harvard Apparatus, Holliston, MA, USA). The central 25 × 25 cm area was defined as the center zone, and total distance traveled and time spent in the center zone were measured.

The elevated plus maze test was performed as previously described (*10*). The apparatus consisted of two open arms (22.5 × 5 cm) and two closed arms of the same size with 15-cm-high gray walls, elevated 50 cm above the floor. Mice were placed at the end of a closed arm and allowed to explore freely for 5 min under white-light illumination (10 lux). Behavior was video-recorded and analyzed using SMART software. Reduced time spent in the open arms was interpreted as increased anxiety-like behavior.

The novelty-suppressed feeding test was performed as previously described (*11*). Mice were fasted for 16-18 h before testing and acclimated to the testing room for 1 h under white-light illumination (400 lux). Each mouse was placed in a corner of a novel rectangular chamber (30 × 40 cm) containing a food pellet at its center. The latency to begin eating was measured, with a maximum of 10 min.

The forced swim test was performed as previously described (*12*), with modifications. Mice were placed in a cylindrical tank filled with tap water maintained at 24 °C and video-recorded for 6 min at 25 or 40 frames per second. Immobility was quantified using DeepLabCut, a deep learning-based pose estimation tool (*13, 14*). The neck, body center, and tail base were tracked, and frames in which the speed of the tail base was below 3 cm/s were classified as immobile. Immobility time was analyzed during the first 2 min of the test, when struggling behavior was most prominent.

**Histological verification of cannula placement**

To verify cannula placement histologically, 0.5 μL per site of 2% Fast Green (Tokyo Chemical Industry, Tokyo, Japan) in 2% acetic acid, filtered before use, was infused through the bilateral cannulae immediately before euthanasia. Mice were then deeply anesthetized by intraperitoneal injection of sodium pentobarbital (100 mg/kg; Nacalai Tesque, Kyoto, Japan) and transcardially perfused with PBS (pH 7.4), followed by 4% paraformaldehyde in 0.1 M phosphate buffer (pH 7.4). Brains were postfixed overnight, cryoprotected in 30% sucrose, and sectioned at 50 μm using a cryostat (CM1860, Leica Biosystems, Wetzlar, Germany). Sections were stored at -30°C in PBS containing 25% glycerol and 25% propylene glycol until use. Sections were mounted on APS-coated glass slides (Matsunami Glass, Osaka, Japan), air-dried, washed with PBS, stained with cresyl violet (Muto Pure Chemicals, Tokyo, Japan), dehydrated sequentially in 95% and 100% ethanol, cleared with xylene, and coverslipped using Mount Quick (Daido Sangyo, Saitama, Japan). Bright-field images were acquired and stitched using an all-in-one microscope (BZ-X710, Keyence, Osaka, Japan) equipped with a 4× (NA, 0.13) or 10× (NA, 0.30) PlanFluor DL objective. Cannula placement within the NAc was confirmed in all mice.

**Flow cytometry**

Flow cytometry was performed as previously described (*15*). Whole blood (40 μL) was incubated with 2 μL of anti-CD16/CD32 antibody (0.5 mg/mL; clone 2.4G2, TONBO Biosciences; RRID: AB_2621487) for 5 min on ice to block Fc receptors, followed by incubation with 0.25 μg of PE-conjugated anti-mouse/human CD45R/B220 antibody (clone RA3-6B2, BioLegend; Cat. No. 103207; RRID: AB_312992) for 15 min on ice. Erythrocytes were lysed with 1 mL of red blood cell lysis buffer (150 mM NH₄Cl, 10 mM NaHCO₃, and 1 mM EDTA) for 7 min at room temperature (RT), followed by centrifugation at 200 × g for 5 min at 4 °C. Cells were washed twice with 1 mL of PEB buffer (Dulbecco’s phosphate-buffered saline [D-PBS; Nacalai Tesque, Kyoto, Japan] containing 2 mM EDTA and 0.5% BSA) and resuspended in 250 μL of PEB buffer. Fluorescent signals were acquired using a CytoFLEX S flow cytometer (Beckman Coulter, Brea, CA, USA), and data were analyzed using FlowJo software (FlowJo LLC, BD Biosciences). Singlets were gated based on forward scatter height and width, and putatively viable cells were gated based on forward and side scatter areas. The gate for B220⁺ cells was defined using unstained controls. Data are presented as the percentage of B220⁺ cells among putatively viable singlets.

**Whole brain c-Fos mapping**

Ninety minutes after behavioral testing, mice were deeply anesthetized with isoflurane and transcardially perfused with heparinized saline (10 U/mL heparin), followed by 4% paraformaldehyde (PFA) in 0.1 M phosphate buffer (PB, pH 7.4), for a total of 5 min. Brains were collected, postfixed in 4% PFA overnight at 4 °C, washed three times with D-PBS (30 min each) at room temperature with gentle shaking, and stored in D-PBS containing 0.05% sodium azide until use.

Based on preliminary optimization of immunostaining conditions, we combined and modified previously described tissue-clearing and whole-mount immunostaining protocols (*16-18*) to obtain clear immunofluorescence signals with low background. Briefly, brains were delipidated in CUBIC-L (10 wt% *N*-butyldiethanolamine, 10 wt% Triton X-100) for 5 days at 37 °C with gentle shaking and then washed three times with PBS (30 min each) at RT. After blocking in CUBIC-HistoVIsion staining buffer (10 mM HEPES, 10%(v/v) Triton X-100, 200 mM NaCl, 0.5%(w/v) casein, 0.05% NaN₃, pH 7.5) at RT for 1 day, anti-c-Fos antibody (clone 2H2, Abcam; Cat. No. ab208942; RRID: AB_2747772) labeled with HiLyte Fluor™ 647 Labeling Kit - NH_2_ (Dojindo, Kumamoto, Japan, LK15) was diluted in the same solution and applied at a final concentration of 5-6 µg/ml. After 7 days incubation at 32 °C with gentle shaking, the brains were washed three times with PBS (30 min each) at RT, postfixed in 1% PFA at 37 °C for 4-5 h, and then washed again three times with PBS (30 min each) at RT. Dehydation was performed at RT through a graded series of methanol (60% and 80%) for 4 h each, followed by incubation in 100% methanol overnight and in fresh 100% methanol for 7 h. The brains were then incubated in a 1:2(v/v) mixture of benzyl alcohol and benzyl benzoate (BABB; Tokyo Chemical Industry, Tokyo, Japan, B2378 and B0064, respectively) at RT overnight for refractive index matching. All dehydration and refractive index-matching solutions were supplemented with *N*-butyldiethanolamine at a final concentration of 0.3%(v/v).

Cleared brains were imaged using a custom-built light-sheet fluorescence microscope (MVX10-LS, Evident, Japan; XY pixel size, 6.61 μm; Z-step, 10 μm) or an UltraMicroscope Blaze (Miltenyi Biotec, Germany; XY pixel size, 5.91 μm; Z-step, 11.4 μm). Autofluorescence signals (488 nm excitation) were acquired as a reference for brain registration. The registration to a brain atlas was performed as described previously (*19*).

Whole-brain c-Fos signals were detected using PHILOW, a deep learning-based algorithm (*20*). Five representative sections per sample, covering the medial prefrontal cortex, hippocampus, and striatum, were manually annotated for c-Fos-positive cells to train the detection model. The trained model was applied to the entire brain volume to predict and binarize c-Fos signals. Using autofluorescence as a reference, images were registered to the Allen Mouse Brain Common Coordinate Framework, and c-Fos signals were assigned to individual brain regions. Regional total signal intensity was calculated by multiplying the mean intensity of binarized c-Fos signals by the voxel count of each region. Regions with zero signals in more than five of the 18 mice were excluded, retaining regions with detectable signals in at least 13 mice. Regional total signals were normalized so that the sum across all brain regions was equal among mice and then divided by the corresponding regional voxel counts to obtain normalized mean c-Fos signal intensity.
